# MKProfiler: A deep learning-driven system for high-throughput 2D phenotyping of maize kernel morphology

**DOI:** 10.64898/2026.12.09.771541

**Authors:** Changqing Guo, Revocatus Bahitwa, Linlin Zhu, Zhuojun Wang, Qiuying Yu, Shaoqi Fan, Abdul Ali Azam, Yiheng Qian, Mingchi Xu, Luyuan Yang, Xiaoran Chen, Hai Wang

**Author notes:** These authors contributed equally to this work (Changqing Guo, Revocatus Bahitwa).

## Abstract

High-throughput and precise phenotyping is fundamental to modern crop genetic analysis and smart breeding. However, maize kernel phenotyping still relies largely on manual measurements or semi-automated methods, capturing morphology primarily through basic geometric traits such as length, width, and area. To address these limitations, we developed MKProfiler (Maize-Kernel Profiler), a fully automated phenotyping system integrating sample identification, kernel detection, instance segmentation, morphological orientation prediction, and trait extraction. Using this system, we established a large-scale phenotypic database comprising 15,278 maize ear samples and 386,386 individual kernels. To overcome the orientation failure and 180^∘^ polarity ambiguity of conventional geometric heuristics on broad or rounded seeds, a ResNet-18 regression model was trained to predict the directed crown-to-pedicel axis ( MAE = 3.38^∘^ ). This model substantially outperformed principal component analysis, maximum Feret diameter, and minimum bounding rectangle baselines, especially on low-aspect-ratio kernels ( 1.0–1.2 ) where conventional methods suffered over 30% catastrophic errors (> 30^∘^). By aligning each segmented kernel contour along this predicted axis and measuring orthogonal widths at 100 equally spaced positions from crown to pedicel, we transformed 2D contours into standardized 100-dimensional continuous full-width shape profiles. Principal component analysis of these profiles showed that the first two components accounted for 90.84% of total morphological variation, capturing continuous population-level shape diversity. Furthermore, a *β*-variational autoencoder (*β*-VAE) compressed the 100-dimensional profiles into five latent features capturing complex nonlinear traits, including contour fullness, width distribution, and localized tapering. Overall, MKProfiler extends kernel phenotyping beyond handcrafted geometric measurements toward high-dimensional learned representations for modern seed phenomics.

## 1. Introduction

Maize (*Zea mays* L.) is one of the world’s most important crops for food, feed, and bioenergy with its productivity and quality closely linked to global food security and agricultural sustainability (Ranum et al., 2014; Shiferaw et al., 2011). Advances in high-throughput sequencing have enabled genome-wide association studies (GWAS) and genomic selection at unprecedented scale, facilitating the large-scale genetic analysis and utilization of crop germplasm (Andorf et al., 2019; Araus and Cairns, 2014; Crossa et al., 2017; Desta and Ortiz, 2014; Gallagher and Chen-Plotkin, 2018; Visscher et al., 2012). However, phenotypic data acquisition has not kept pace with these advances and continues to depend heavily on labor-intensive manual measurements. This imbalance between rapidly expanding genotypic resources and comparatively limited phenotypic data has become a major bottleneck in modern crop improvement and precision breeding (Furbank and Tester, 2011).

As the reproductive structures that transmit and store genetic information, maize kernels are also key agronomic organs that directly contribute to grain yield and food security (Bohra et al., 2022; Song et al., 2021). Kernel traits, including weight, length, width (maximum breadth), perimeter, area, and shape, influence yield, processing quality, and storage properties and are important for germplasm evaluation, genetic improvement, and functional gene discovery (Gupta et al., 2006; Liu et al., 2017; Wang et al., 2023). Traditionally, kernel weight traits such as hundred-kernel weight are measured manually, while standardized kernel images can be analyzed digitally to obtain geometric features including length, width, area, perimeter, and aspect ratio (Chen et al., 2016; Ma et al., 2021; Vithu and Moses, 2016).

Although these approaches are straightforward and widely used (Flint-Garcia et al., 2005; Upadyayula et al., 2006), their accuracy and reliability can decline when analyzing large populations or images affected by shadows, background noise, kernel overlap, and complex morphology. More importantly, conventional phenotyping depends primarily on a small set of predefined geometric descriptors, limiting its ability to capture continuous and fine-scale variation in kernel morphology, including contour shape, symmetry, and localized structural features. Therefore, these methods provide only a partial representation of kernel phenotypic diversity and are increasingly inadequate for the high-resolution characterization required in modern seed phenomics and intelligent breeding (Furbank and Tester, 2011).

Recent advances in computer vision (CV) and deep learning (DL) have accelerated the transition of plant phenotyping from manually defined traits towards automated, data-driven characterization of complex phenotypes (Kolhar and Jagtap, 2023; Wang et al., 2021). Deep learning models have achieved strong performance in object detection, image segmentation, classification, and feature extraction, with widely used architectures such as You Only Look Once (YOLO) (Redmon et al., 2016), U-Net (Ronneberger et al., 2015), Single Shot MultiBox Detector (SSD) (Liu et al., 2016), and Mask R-CNN (He et al., 2017) demonstrating their utility for agricultural image analysis under challenging conditions (Cui et al., 2026; Kamilaris and Prenafeta-Boldú, 2018; Konstantinos et al., 2018). More recently, the integration of YOLO-based detection with SAM segmentation has expanded the potential for automated plant phenotyping, including applications such as TopoRefineSAM for plant organ segmentation and MaizeEar-SAM for zero-shot maize ear phenotyping (Chen et al., 2026; Zaremehrjerdi et al., 2025). Compared with manual measurements and rule-based kernel phenotyping analysis methods, DL-based phenotyping can process a large number of samples efficiently while maintaining robust performance in the presence of complex backgrounds, occlusion, kernel adhesion, and substantial morphological variation. These advances have established CV and DL as important technologies for high throughput phenotyping in modern agriculture and digital breeding (Singh et al., 2018). Such approaches have been increasingly applied to major cereal crops, including maize, wheat, and rice, enabling scalable phenotypic characterization across large germplasm collections (Brewer et al., 2006; Fan et al., 2026a, 2026b; Miller et al., 2017; Tanabata et al., 2012).

Despite continued advances in image-based phenotyping, most existing approaches focus on extracting predefined morphological traits rather than discovering novel phenotypic features directly from image data (Liu et al., 2023). As seed phenotyping moves towards the era of intelligent seed phenomics (Seed Phenomics 5.0) (Song et al., 2026), there is increasing demand for multidimensional, high-throughput approaches that can capture morphological variation beyond conventional measurements. Some studies have addressed this limitation by extending basic traits such as kernel length, width, and area with local contour descriptors or width measurements at multiple positions along the longitudinal axis, thereby capturing regional differences in kernel shape (Miller et al., 2017). Although these approaches provide a more detailed representation of morphology, they remain dependent on manually defined descriptors and consequently capture only a limited subset of the information contained in kernel images (Tanabata et al., 2012). For example, two maize kernels may have similar length, maximum width, area, and weight while differing substantially in contour fullness, position of maximum-width, apical expansion, basal constriction, or local curvature.

Such fine-scale and spatially distributed characteristics collectively contribute to overall kernel shape but are difficult to comprehensively describe using a small set of handcrafted measurements. Therefore, substantial morphological information remains embedded in kernel images but inaccessible to conventional phenotyping approaches, highlighting the need for data-driven methods capable of learning comprehensive representations of kernel shape.

Advances in representation learning have enabled deep neural networks to automatically learn latent representations from complex biological morphological data, reducing reliance on manually defined descriptors (Arafa et al., 2023; Gomari et al., 2022; Way and Greene, 2018). Among these approaches, the Variational Autoencoder (VAE) provides an unsupervised framework for learning continuous, low-dimensional latent representations that capture complex patterns of morphological variation (Kingma and Welling, 2013). Studies in medical imaging have shown that such learned representations can capture biologically meaningful variation and support applications including phenotype classification, genetic association analyses and trait prediction (Yun et al., 2024). Applying deep representation learning to maize kernel phenotyping could therefore move morphological characterization beyond conventional handcrafted measurements by capturing previously inaccessible patterns of shape variation. This approach offers a promising route towards more comprehensive quantitative phenotyping and may facilitate the genetic dissection of kernel morphology and its application in precision breeding.

Despite these advances, most image-based phenotyping approaches still rely on a limited set of predefined morphological measurements such as length, width, area, and perimeter, rather than learning novel phenotypic features directly from raw image data (Liu et al., 2023). For example, Miller et al. (2017) applied principal component analysis (PCA) to kernel contour point sets, but the kernels were not orientation-normalized, limiting the biological comparability of the resulting shape representations. Similarly, widely used seed phenotyping tools such as SmartGrain extract only a small number of predefined shape parameters from automatically detected seed outlines (Tanabata et al., 2012) and rely on heuristic geometric operators, such as the principal component axis of contour coordinates, maximum Feret diameter, or minimum area bounding boxes to define seed length and orientation. While effective for elongated grains such as rice or wheat, these purely geometric heuristics frequently fail in maize kernels with low aspect ratios (e.g., broad, rounded, or wedge-shaped kernels), where the geometric major axis diverges sharply from, or even becomes orthogonal to, the true biological crown-to-pedicel axis. Moreover, geometric axes are inherently undirected and cannot resolve the 180^∘^ apical–basal polarity between the crown and pedicel. These approaches therefore provide limited representation of continuous spatial variation along the kernel longitudinal axis, such as the complete width distribution from crown to pedicel, and offer little capacity to identify higher order morphological features beyond researcher-defined descriptors.

To address these limitations, we developed MKProfiler, an investigator-developed hardware-software ecosystem and representation learning framework that advances seed morphometry from discrete scalar measurements to continuous, generative shape profiling (Fig. 1). The main contributions of this work are as follows: (i) Synchronized end-to-end phenotyping pipeline: We engineered a multi-task automated architecture that simultaneously parses sample metadata, digital balance readouts, and pixel-level kernel contours from a single raw frame, eliminating manual bottlenecks in post-harvest assessment. The system enables automated conversion of raw images into structured phenotypic datasets while maintaining robust performance across diverse kernel shapes and colors. (ii) An accessible imaging platform: We built a low-cost (∼$60), accessible, and scalable imaging platform for rapid kernel image acquisition. (iii) Morphological orientation standardization: We deployed a ResNet regression model to predict the crown-to-pedicel morphological axis of each kernel, overcoming the high failure rates of conventional geometric heuristics on low-aspect-ratio kernels and establishing a standardized coordinate system that minimizes variation caused by random kernel orientation. (iv) High-dimensional contour profiling: We transformed standardized 2D kernel contours into continuous 100-dimensional full-width profiles, extending phenotyping from discrete scalar measurements to spatially resolved characterization of kernel shape. (v) Latent morphology discovery: We combined PCA with a *β* -VAE to characterize population-level morphological variation and identify five non-orthogonal latent features representing nonlinear shape characteristics including contour fullness, basal tapering, and curvature. (vi) Open-Source GUI software tool: We developed a user-friendly, open-source graphical user interface (GUI) software package accompanying MKProfiler for phenotype visualization, interactive outlier inspection and correction, and latent morphological variation exploration.

**Fig. 1.**
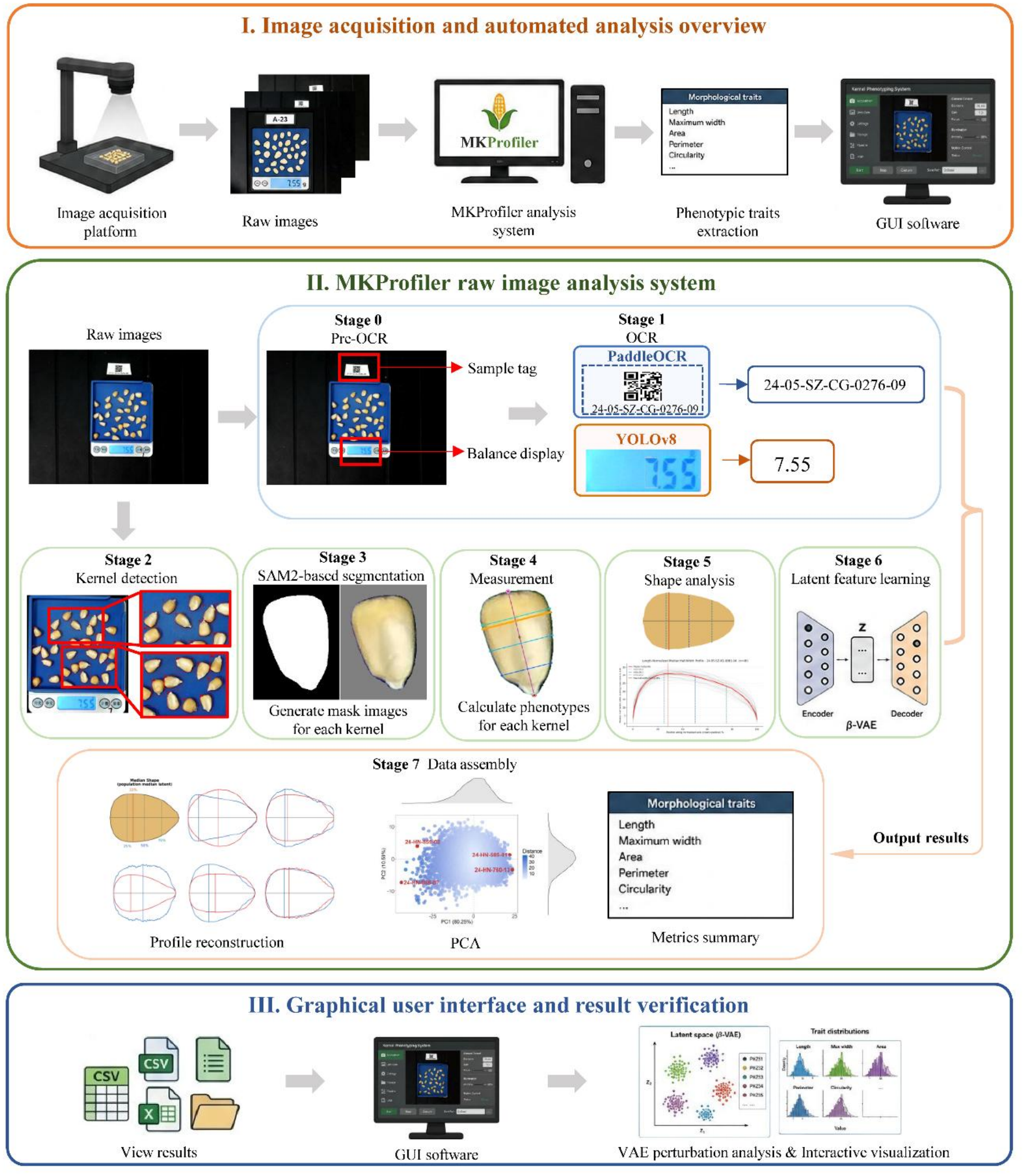
Overall workflow of MKProfiler for automated high-throughput maize kernel phenotyping. **(I)** Image acquisition and automated analysis overview. High-resolution RGB raw images of maize kernels were acquired using a custom-built image acquisition platform. These images were subsequently processed through the MKProfiler system to extract standardized phenotypic traits, which were then visualized and validated using the GUI software. **(II)** Raw image analysis system. The MKProfiler backend system consists of eight sequential stages. Stage 0, pre-OCR localization of the sample tag and electronic balance-display; Stage 1, recognition of sample name using PaddleOCR and electronic balance weight readouts using a fine-tuned YOLOv8n model; Stage 2, maize kernel detection using a fine-tuned YOLOv11x model; Stage 3, SAM2-based instance segmentation to generate pixel-level kernel masks; Stage 4, extraction of conventional morphological measurements, including kernel length, maximum width, area, perimeter, and circularity, based on the predicted morphological axis; Stage 5, construction of representative two-dimensional kernel shapes using standardized width profiles; Stage 6, learning of low-dimensional latent space features from representative kernel shapes using a *β* -VAE; and Stage 7, integration and export of raw images, sample information, phenotypic traits, and latent space features into structured output files. **(III)** Graphical user interface for analysis and result verification.

## 2. Materials and Methods

### 2.1 Maize kernel materials and image acquisition

The maize materials were grown at the Sanya Hongqi Base of China Agricultural University (Sanya, Hainan Province, China, 109°12′50.40″E, 18°21′37.07″N, altitude 101 m). The experimental panel comprised 61 diverse maize germplasm accessions, including hybrids, inbred lines, and local landraces representing major ecological regions of China, such as the northern spring maize region and the Huang–Huai summer maize regions (Supplementary Table S1). Multiple plants were grown for each accession. At maturity 15,278 healthy maize ears were harvested, with each ear considered an independent phenotypic sample. After harvest, the ears were naturally air-dried to a stable moisture content. To minimize positional effects along the cob, plump kernels without visible disease symptoms or mechanical damage were randomly selected from each ear. Each ear contributed 8 to 66 kernels, with a mean of 26 and a median of 25 kernels per sample. The resulting collection encompassed substantial natural variation in kernel size, shape, and color, providing a diverse material set for evaluating the robustness of the phenotyping framework.

Image acquisition was performed using a custom–built, low-cost imaging platform (Fig. 2a) comprising a high–resolution document camera (GP–2000, Comet Co., Guangzhou, China), a 3D-printed weighing tray (10 × 10 cm) for kernel placement and pixel-to-millimeter calibration (∼19 pixels/mm), a high–precision electronic balance, and a workstation computer. The GP–2000 device was fixed at a height of 310 mm and equipped with a 15–megapixel RGB industrial lens, producing images at a resolution of 5408 × 4056 pixels. A matte black natural rubber mat was used as the imaging background to provide high contrast with the kernels. Before imaging, kernels were spread evenly across the tray with minimal overlap. To evaluate the robustness of the phenotypic pipeline under different background conditions, trays with light blue, blue, and green surfaces were also used. Kernels were placed without controlling their orientation to retain natural directional variation. The tray was positioned directly on a tared electronic balance to record sample mass during image acquisition. A unique identification tag was placed within the camera field of view alongside each kernel sample, enabling image-based sample identification and synchronization of phenotypic and mass measurements (Fig. 2b).

**Fig. 2.**
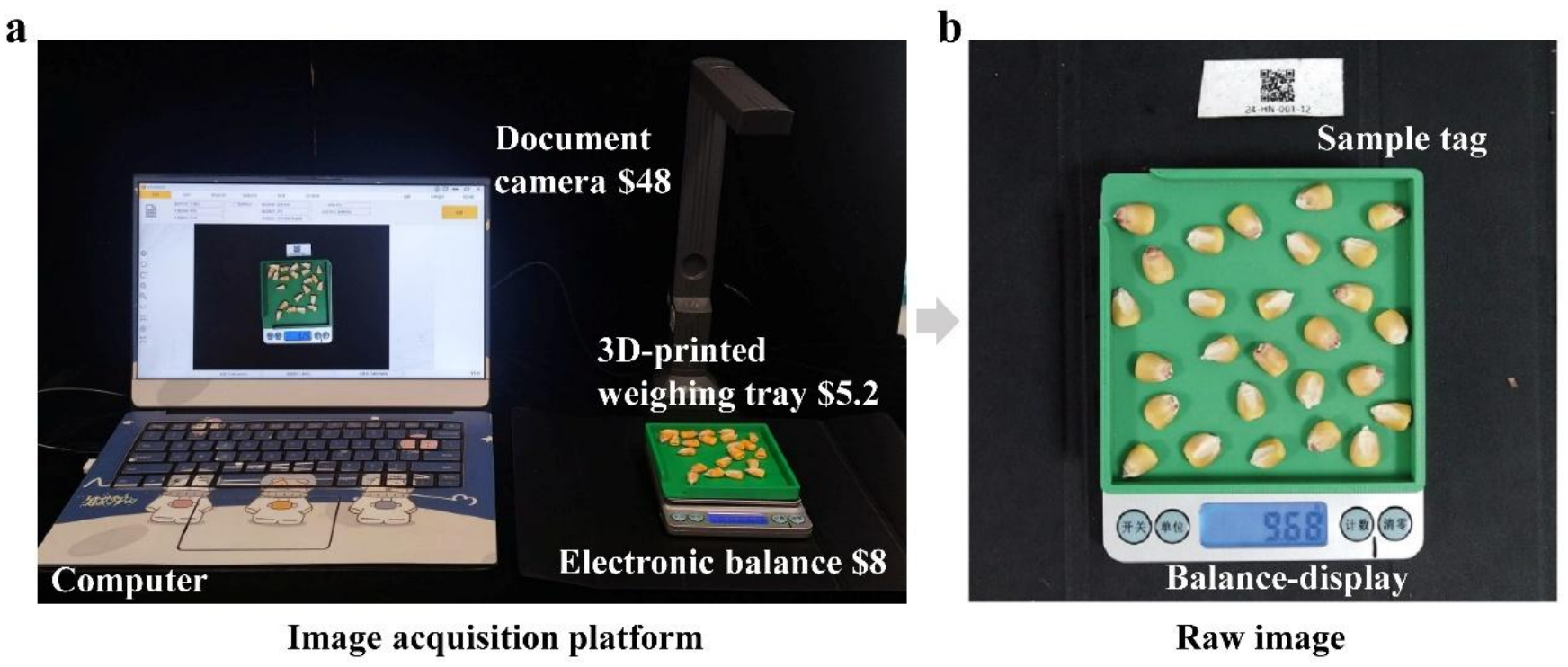
Hardware architecture of the kernel image acquisition platform and example raw image. **(a)** Hardware configuration of the kernel image acquisition platform, including a document camera, a high-precision electronic balance, a 3D-printed weighing tray, and a computer. The document camera is mounted above the balance to simultaneously capture kernel images, the sample tag, and the balance weight readouts. **(b)** Representative raw image acquired by the system, showing maize kernels placed on the weighing tray, the sample tag (including a QR code and sample name), and the electronic balance. Raw images serve as input to the subsequent automated phenotyping system.

All images were acquired under standardized conditions, with camera height, exposure time, ISO, white balance, and focal length kept constant to ensure image consistency and reproducibility across batches. In total, 15,278 raw RGB images were collected and processed directly through the automated phenotyping pipeline for kernel detection, instance segmentation, morphological orientation prediction, and phenotype extraction.

### 2.2 Manual measurement of kernel length and maximum width

To validate the accuracy of the automated phenotyping system, 20 maize ears were collected independently for manual measurement. From each ear, 10 kernels were randomly selected as candidate validation samples. For each measurement replicate, five kernels were randomly selected from the 10 candidate and arranged side by side without overlap. For maximum width measurement, kernels were oriented upright, whereas for length measurement, they were positioned horizontally along their morphological axis. The combined width or length of the five kernels was measured using a physical ruler (Supplementary Fig. S1c–d). This procedure was repeated three times for each ear. The mean measurement across the three replicates was divided by five to obtain the average maximum width or length per kernel for each ear.

### 2.3 Sample information parsing and kernel contour extraction

We developed a multi-stage automated backend system for sample information parsing, kernel detection and contour extraction by integrating You Only Look Once (YOLO), PaddleOCR, and the Segment Anything Model 2.1 (SAM2) (Ravi et al., 2025). The system comprises five modules: (i) a YOLOv11-label detector for identifying the QR code label and electronic balance-display; (ii) PaddleOCR for extracting sample name from the detected labels; (iii) a lightweight YOLOv8 model for recognizing the seven-segment digits on the balance-display; (iv) a YOLOv11-kernel detector for localizing individual maize kernels; and (v) SAM2 for generating high-precision instance segmentation masks and extracting kernel contours.

First, YOLOv11-label was deployed on the raw images to detect the sample tag and electronic balance-display. Object-detection annotations were generated using the Roboflow platform (https://roboflow.com/). The YOLOv11-label and YOLOv11-kernel models were trained using a dataset of 120 raw RGB images, randomly divided into training (70%), validation (15%), and test (15%) sets. Data augmentation including random flipping, grayscale conversion, and random noise injection, was applied only to the training set. Model training was executed on a workstation equipped with an NVIDIA RTX TITAN GPU using PyTorch 2.4.1+cu121 and CUDA 12.1. Both models were initialized with pretrained YOLOv11x weights. YOLOv11-label was trained for 200 epochs and YOLOv11-kernel was trained for 300 epochs, using a batch size of 4 and an early stopping patience of 30 epochs to limit overfitting.

Following label detection, PaddleOCR with the PP-OCR architecture was used to extract the sample name from the tag region (Li et al., 2022), thereby linking each raw image to its corresponding sample metadata.

Sample weight was obtained from the electronic balance using a two-stage detection approach. Because seven-segment displays differ substantially from conventional text and occupy only a small portion of the original image, direct OCR or digit detection can be unreliable. To improve recognition accuracy, YOLOv11-label first localized the balance-display, after which the detected region was cropped and uniformly resized to 1280 × 512 pixels. Individual digits within the cropped display were then annotated and used to train a lightweight YOLOv8n model specifically for seven-segment digit recognition. During inference, the model detected and classified individual digits, which were subsequently ordered by their x-coordinates and concatenated to reconstruct the complete weight value.

For kernel extraction, YOLOv11-kernel was first applied to the raw images to detect candidate kernels. The resulting bounding boxes were filtered using the predefined tray boundary to remove detection outside the sampling area, followed by area-based filtering to exclude non-kernel objects such as pericarp fragments and dust. This filtering strategy improved detection robustness across the different tray colors (light blue, blue, green) and background conditions. The refined kernel bounding boxes were then provided as prompts to SAM2, which generated pixel-level segmentation masks for each kernel.

### 2.4 Kernel orientation prediction

We deployed a deep learning module to predict the morphological orientation of individual maize kernels. The orientation was defined as a directed axis originating from the crown (apical) region, passing through the geometric centroid, and pointing toward the pedicel (basal) region (Fig. 3a). This axis provides a consistent biological reference for subsequent shape profiling. Single-kernel RGB image patches were extracted from the SAM2 segmentation masks to generate the orientation annotation dataset. To facilitate efficient and consistent annotation, we developed dedicated software that automatically calculated the geometric centroid of each kernel using OpenCV’s cv2.moments function and displayed a rotatable directional arrow anchored at the centroid. Annotators adjusted the arrow interactively to align it with the pedicel direction. The final arrow angle ( *θ*) was converted into a two-dimensional unit vector v = (cos *θ* , sin *θ*) , which served as the manually annotated reference value for supervised model training (Fig. 3b, Supplementary Fig. S2).

**Fig. 3.**
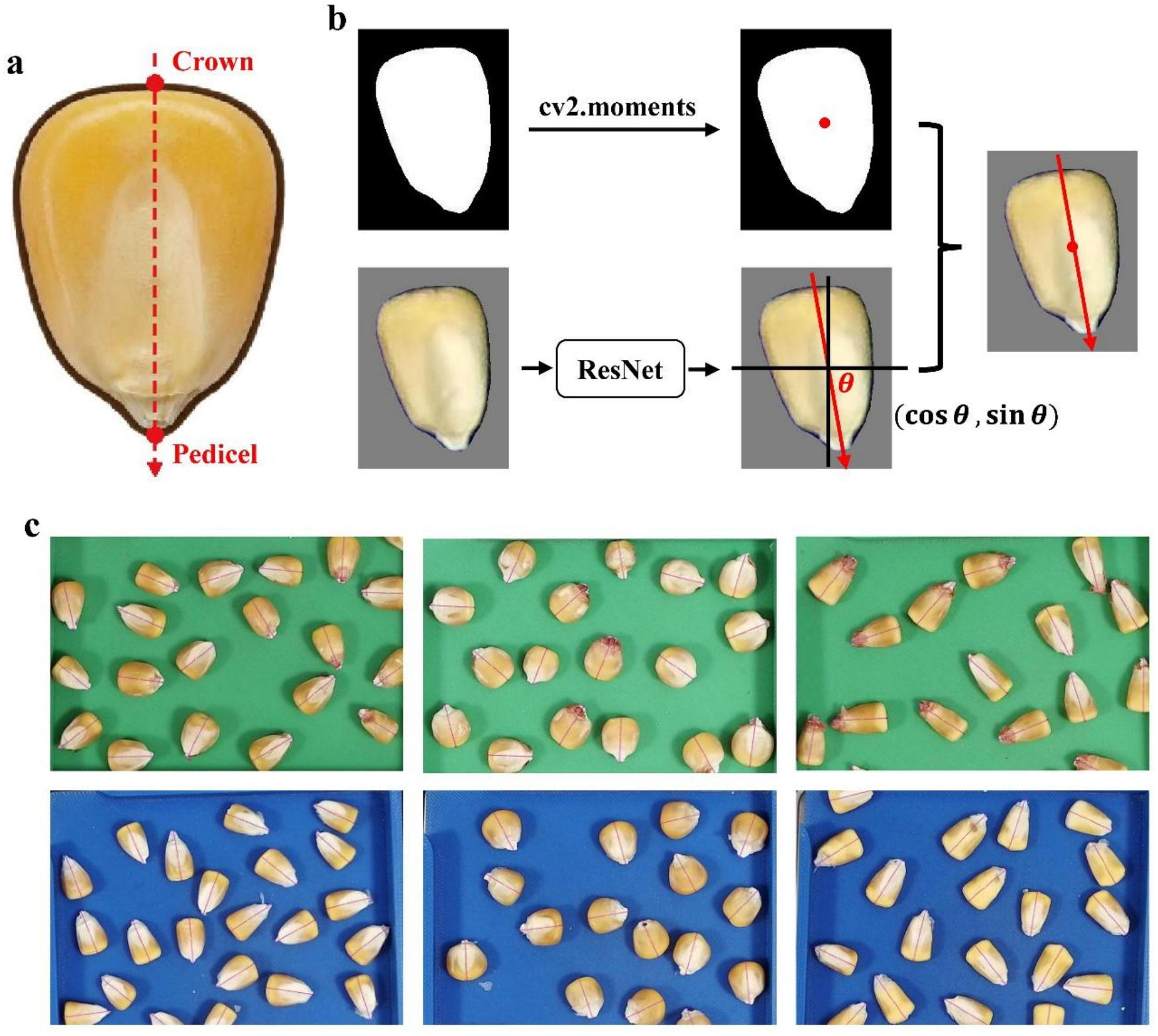
Definition, prediction pipeline, and performance validation of the maize kernel morphological axis. **(a)** Definition of kernel orientation and morphological axis. The kernel orientation is defined as a directional unit vector pointing from the crown to the pedicel. The morphological axis is defined as the unique straight line passing through the geometric centroid along this orientation, intersecting the kernel boundary at the crown and pedicel to establish a unified coordinate reference system. **(b)** Pipeline for kernel orientation prediction. The geometric centroid is extracted from the black-and-white binary kernel mask using OpenCV’s moments function. Simultaneously, the cropped single-kernel image is processed through a ResNet-18 regression model to predict the orientation vector (cos *θ* , sin *θ*). This predicted directional vector, anchored at the geometric centroid, defines the morphological axis. **(c)** Representative predictions of the morphological axis across diverse kernel shapes. The predicted axes are overlaid on randomly oriented kernels imaged on green and blue trays to demonstrate robust performance under different backgrounds.

A total of 8,319 kernel images were manually annotated for morphological orientation. After excluding 673 ambiguous samples, including kernels with severe morphological anomalies, damaged contours, or unclear crown and pedicel landmarks, 7,646 kernels with reliable orientation labels were retained. To preserve their original geometry, kernel patches were zero padded along the shorter dimension to maintain the aspect ratio and then resized to 256 × 256 pixels, thereby avoiding shape distortion from anisotropic scaling. The resulting dataset was randomly divided into training, validation, and test sets at an 8:1:1 ratio.

The orientation prediction model utilized ResNet-18 as the backbone and took a single kernel RGB image patch as input, producing the two components (*v_x_*, *v_y_*) of a two-dimensional direction vector. Representing orientation as a unit vector rather than directly regressing the angle avoids the periodic discontinuity between (0^∘^ and 360^∘^) thereby improving regression stability. The task was formulated as a continuous regression problem, with model parameters optimized by minimizing the angular discrepancy between the predicted and ground-truth orientation vectors.

Model training was conducted on a commercial cloud server equipped with a single NVIDIA RTX 4090 GPU with PyTorch 2.4.1+cu121. Training was performed for up to 300 epochs with a batch size of 32, an initial learning rate of 0.0001, and a weight decay of 0.0001. Early stopping with a patience of 30 epochs was applied to reduce overfitting, and the random seed was fixed at 42 to ensure reproducibility.

For each segmented kernel, the trained model predicted its morphological direction vector. Together with the kernel’s geometric centroid, this vector defined a standardized morphological axis that served as the reference coordinate system for subsequent phenotypic analysis. Kernel length, maximum width, longitudinal width profiles, and other contour-based features were then extracted relative to this axis, ensuring consistent measurements and direct comparability across samples. To systematically benchmark the necessity and superiority of the supervised ResNet-18 orientation model against conventional heuristic approaches, we compared its predictions on the independent test set (*n* = 766) against three widely used geometric axis estimators extracted directly from the binary SAM2 masks: (i) PCA major axis, computed as the first eigenvector of the 2D spatial coordinates of all contour pixels; (ii) Max-Feret, defined as the axis connecting the two contour vertices with the maximum Euclidean distance (maximum caliper diameter); and (iii) minAreaRect, defined as the major axis of the minimum-area oriented bounding rectangle calculated via OpenCV’s cv2.minAreaRect function.

### 2.5 Morphological trait extraction and analysis

The predicted kernel morphological axis was used as a standardized reference coordinate system to minimize positional and rotational variation arising from random kernel placement during imaging. For each segmented kernel, the external contour was extracted from the binary SAM2 mask, from which conventional geometric measurements, including area, perimeter, and circularity were calculated.

**Kernel Area** (***A***) was calculated using the Shoelace formula applied to the ordered sequence of contour vertices (*x_i_*, *y_i_*) for *i* = 1, 2, . . . , *n*:

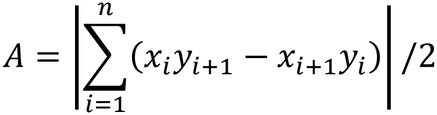

where (*x_n_*_+1_, *y_n_*_+1_) = (*x*_1_, *y*_1_).

**Perimeter** (***P***) was computed as the sum of Euclidean distances between consecutive contour points:

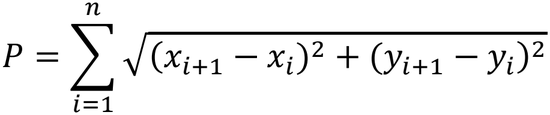

where again (*x_n_*_+1_, *y_n_*_+1_) = (*x*_1_, *y*_1_).

**Circularity** (***C***) was defined according to Schwarz (Schwarz, 1980):

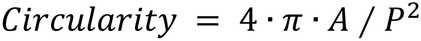

A circularity value of 1 represents a perfect circle, with progressively lower values indicating increasing deviation from a circular contour.

To capture morphological variation beyond conventional scalar measurements, we established a standardized two-dimensional contour profiling approach that represents kernel shape as a continuous function along its longitudinal axis. Each kernel was first aligned according to its predicted morphological axis. For kernel *i*, the axis length *L_i_* was defined as the Euclidean distance between the crown (apical) and the pedicel (basal) boundary points. The axis was then normalized to unit length and divided into 100 equally spaced relative positions *p* ∈ {1,2, … ,100} , with *p* = 1 corresponding to the crown tip and *p* = 100 to the pedicel base. At each sampling position *p*, a line perpendicular to the morphological axis was extended across the kernel, and its intersection with the left and right contours were identified. The corresponding orthogonal distances from the axis to the two contour boundaries were recorded as 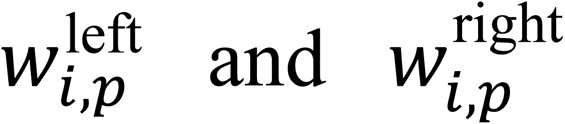 (Fig. 4-I) respectively. For the *i*-th kernel, the normalized half-width at position *p* was formulated as:

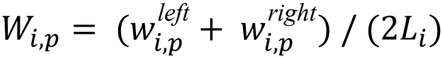

where *W_i_*_,*p*_ represents the standardized relative half-width at position *p* along the kernel morphological axis. Computing half-widths across all 100 sampling positions mapped the 2D contour into a continuous 100-dimensional standardized profile.

**Fig. 4.**
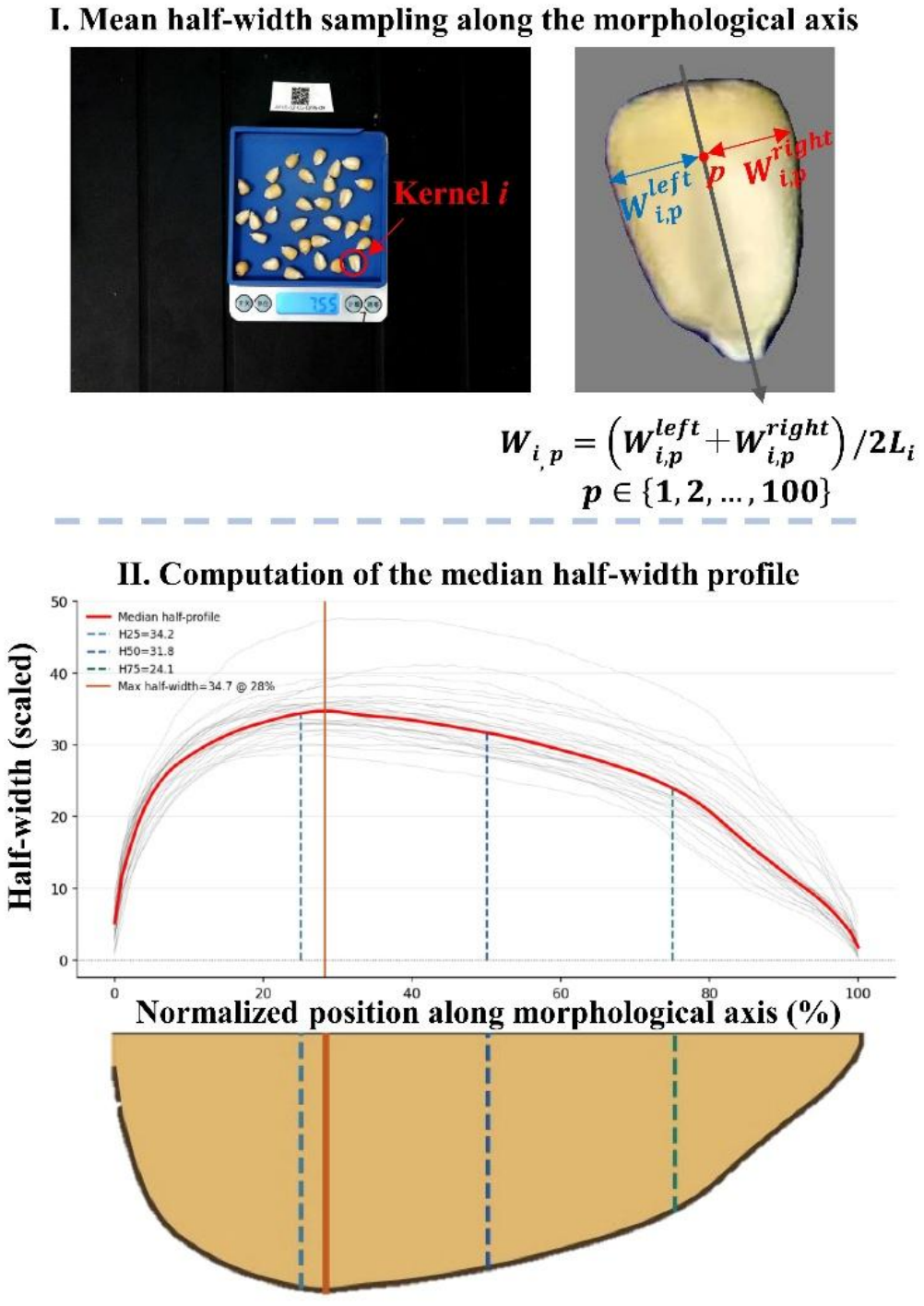
Construction of the representative 2D kernel shape from normalized width profiles. **(I)** Mean half-width sampling along the morphological axis. Based on the predicted morphological axis, equally spaced sampling is performed along the normalized length for each kernel (*i*). At each sampling position *p* (*p* ∈ {1,2, … ,100}), the left half-width 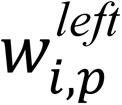 and right half-width 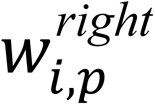 are measured as the orthogonal distances from the morphological axis to the kernel boundary. The effective half-width at position *p* is calculated as their average: 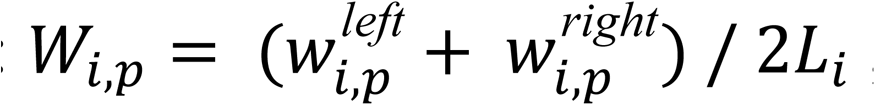, generating a standardized symmetric half-width profile for each kernel. **(II)** Computation of the median half-width profile. For each sample, the median half-width is calculated across all kernels at every normalized position to generate the representative median half-width profile (red line). Vertical dashed lines indicate key morphometric parameters along the normalized axis, including half-width at 25%, 50%, and 75% relative length, as well as the position of maximum half-width.

To obtain a representative shape profile for each ear sample, the profiles of all (n) kernels collected from sample (S) were aggregated. At each of the 100 standardized positions, the median normalized half-width was calculated (Fig. 4-II):

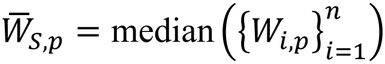

The aggregated function *W̅_S_* = (*W̅_S_*_,1_, *W̅_S_*_,2_, … , *W̅_S_*_,100_) constitutes the standardized 2D half-width profile for sample *S*. Multiplying by 2 yields the full-width profile representation:

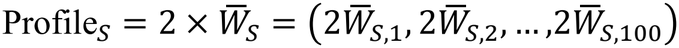

Thus, each ear sample was concisely represented by a standardized 100-dimensional continuous vector that captures the spatial distribution of kernel width along the crown-to-pedicel axis, providing a higher-resolution description of kernel morphology than conventional scalar measurements.

### 2.6 *β*-VAE-based latent phenotype learning

To learn low-dimensional representations of the standardized kernel shape profiles described in Section 2.5, we employed a *β* -VAE. Before training, the 100-dimensional sample-level Profile*_S_* were Z-score normalized across sampling positions to remove differences in scale and ensure comparable contributions from all dimensions.

The dataset comprised 15,278 sample-level profiles, which were randomly divided into training (70%), validation (20%), and test (10%) sets. The encoder consisted of two sequential one-dimensional convolutional layers that progressively transformed the 100-dimensional input into a five-dimensional latent space (*d*_latent_ = 5). Rather than mapping each input directly to a single latent vector, the encoder parameterized a Gaussian latent distribution by estimating its mean vector *μ* and log-variance vector log *σ*^2^. The standard deviation was obtained as *σ* = exp(0.5 log *σ*^2^) , and latent variables were sampled using the reparameterization trick:

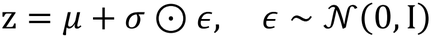

where ⊙ denotes element-wise Hadamard multiplication and ***ε*** is standard normal noise. The decoder then reconstructed the original 100-dimensional shape vector from the sampled latent representation **z**. This architecture enabled the model to encode complex kernel shape variation into a compact latent space while retaining information necessary for accurate profile reconstruction.

During model training, reconstruction fidelity and Kullback–Leibler (KL) divergence were jointly optimized. The total objective loss function was defined as:

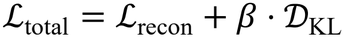

where ℒ_recon_ represents the Mean Squared Error (MSE) between the original and reconstructed shape vectors, D_KL_ denotes the KL divergence between the parameterized Gaussian posterior and the standard normal prior N(0, I) , and *β* serves as the regularization weight. The parameter *β* controls the strength of latent-space regularization and was set to 0.001. This weak regularization placed greater emphasis on reconstruction fidelity than on strong latent disentanglement, allowing the five-dimensional representation to retain subtle morphological differences among maize samples.

### 2.7 Principal component analysis of kernel median shape profiles

To dissect the dominant patterns of variation in maize kernel contours and provide a classical linear baseline for comparison with *β*-VAE latent representation learning, PCA was performed on the Z-score normalized 100-dimensional shape vectors (Profile*_S_*, as defined in Sections 2.5 and 2.6).

For each sample *S*, the low-dimensional morphological representation score along the *k*-th component (PC*_S_*_,*k*_) was calculated by projecting its Z-score normalized profile vector x*_S_* onto the corresponding eigenvector:

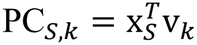

The top principal components capturing the vast majority of cumulative variance were retained as interpretable linear traits for subsequent phenotype analysis.

### 2.8 Model evaluation metrics

To quantitatively evaluate object detection, end-to-end OCR, kernel counting, orientation regression, and continuous shape profile reconstruction across the multi-stage framework, a unified evaluation protocol was established:

#### 2.8.1 Object detection and instance segmentation metrics

The performance of YOLO object detection models (for labels, weighing screens, digital weight digits, and kernels) was evaluated using Precision, Recall, Mean Average Precision at IoU 0.5 (mAP50), and Mean Average Precision averaged over IoU thresholds 0.5 to 0.95 (mAP50-95):

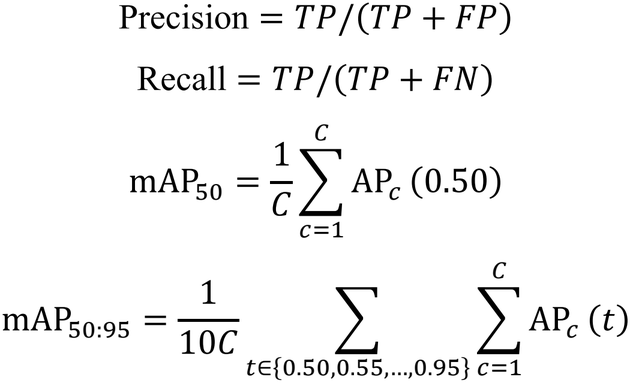

where *TP*, *FP* , and *FN* denote true positives, false positives, and false negatives, respectively, *C* represents the number of target classes, and AP*_c_* is the area under the Precision-Recall curve for class *c* . Spatial overlap between SAM 2.1 segmentation masks and ground-truth masks was assessed via Intersection over Union (IoU = |*A* ∩ *B*|/|*A* ∪ *B*|).

#### 2.8.2 End-to-end OCR and kernel counting metrics

Non-destructive data collection across 500 randomly sampled tray images was evaluated in two aspects:

Sample-level exact-match accuracy: The accuracy of weight digit and tag text extraction was defined as the percentage of tray samples where the predicted string matched the ground truth exactly (zero error):

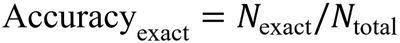

Kernel counting fidelity: Evaluated using Mean Absolute Error (MAE_count_ = 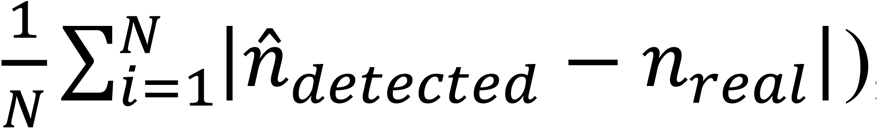 exact agreement rate (%Exact = *N _zero_error_/N),* Pearson correlation coefficient (*r*), and the coefficient of determination (*R*^2^).

#### 2.8.3 Kernel orientation regression metrics

To address the circular continuity of angular prediction, the ResNet-18 model predicted unit direction vectors (cos *θ* , sin *θ*) trained with an angular loss *L* = 1 − cos(*θ*, *θ*^^^). Prediction accuracy was quantified using:

Circular angle error (Δ*θ*):

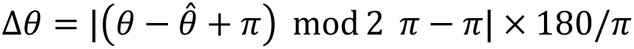

Summary statistics: Performance was reported via Mean Absolute Error 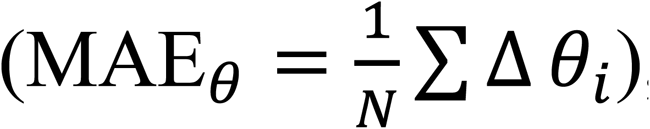, percentiles (P50, P90, P95), accuracy thresholds (% < 5^∘^ and % < 10^∘^ ), and mean cosine similarity (Mean Cosine= 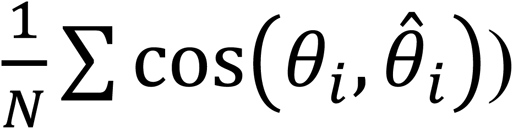

For the benchmark comparison against conventional geometric baselines (PCA major axis, Max-Feret, and minAreaRect), because these heuristic operators yield undirected axes with a 180^∘^ directional ambiguity, their angular errors were generously evaluated as the acute angle ( ∈ [0^∘^, 90^∘^]) between the heuristic axis line and the ground-truth crown-to-pedicel axis, whereas our ResNet-18 model was strictly evaluated on the full directed circular range ( ∈ [0^∘^, 180^∘^] ). To evaluate the sensitivity of orientation estimation to kernel roundness, test kernels were stratified into three aspect ratio intervals (1.0–1.2, *n* = 239; 1.2–1.5, *n* = 342; and 1.5–2.0, *n* = 182 ) defined by the ratio of maximum to minimum Feret diameter. Catastrophic axis failure was defined as an angular deviation exceeding 30^∘^.

#### 2.8.4 Continuous shape profile reconstruction metrics

The reconstruction fidelity of the standardized 100-dimensional continuous shape profiles (denormalized to the scaled full-width scale) was evaluated on the test set (*n* = 1,528) using:

Profile root mean square error (RMSE*_i_*):

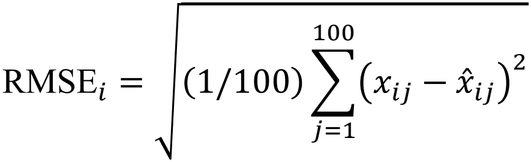

Profile IoU ( IoU*_i_* ): Measuring the curve envelope overlap ratio between original profile *x_ij_* and reconstructed profile *x*^*_ij_*:

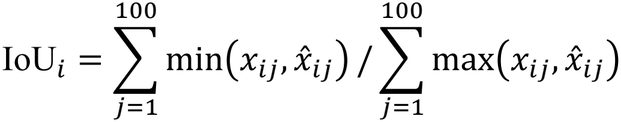

Detailed network architectures, training configurations, and hyperparameter specifications for all models are provided in Supplementary Table S2.

### 2.9 Development of a GUI software for result visualization

To facilitate intuitive visualization, interactive analysis, and seamless deployment of our system, we developed a GUI software package accompanying the MKProfiler backend system. The GUI software was implemented in Python 3.11, with the user interface constructed using PySide6 based on the Qt framework. The image-processing backend incorporates OpenCV, while tabular data manipulation and analytical plotting are managed via pandas, onnxruntime and Matplotlib, respectively.

## 3. Results

### 3.1 Automatic extraction of sample information, kernel contours, and validation of detection accuracy

Accurate identification of samples and individual kernels is essential for reliable high-throughput phenotyping. We therefore first established an automated metadata-extraction workflow capable of recognizing sample tags, and seven-segment electronic balance readouts. The YOLOv11-label model localized sample-label regions with near-perfect performance on the independent test set achieving a box precision of 0.997, recall of 1.000, an mAP_50_ of 0.995, and mAP_50−95_ of 0.939. Here (mAP_50_ ) denotes mean average precision at an IoU threshold of 0.5, whereas mAP_50−95_ represents the mean average precision across IoU thresholds from 0.5 to 0.95. The detected label regions were subsequently processed using PaddleOCR to automatically extract sample name and link each image to its corresponding sample metadata. For electronic balance readouts, the lightweight YOLOv8n model achieved precision above 0.95 across all digit classes, enabling reliable automated extraction of sample kernel weight information. For kernel detection, the fine-tuned YOLOv11-kernel model was deployed to the raw RGB images, followed by SAM2-based instance segmentation to generate pixel-level masks and detailed kernel contours (Fig. 5a). On the independent test set, YOLOv11-kernel correctly detected 821 kernel instances (true positives) while producing only three false-positive detections, demonstrating high detection accuracy (Fig. 5b). Tray boundary filtering and area-based outlier removal further eliminated non-kernel artifacts including chaff, seed coat fragments, and dust particles. Applied to the complete dataset of 15,278 images, the pipeline detected and localized 386,386 individual maize kernels. The resulting bounding boxes were then provided to SAM2 as spatial prompts for instance segmentation. Visual inspection showed that SAM2 accurately delineated kernels with diverse shapes and complex boundaries, including the crown, pedicel, lateral margins, and subtle contour notches (Fig. 5c).

**Fig. 5.**
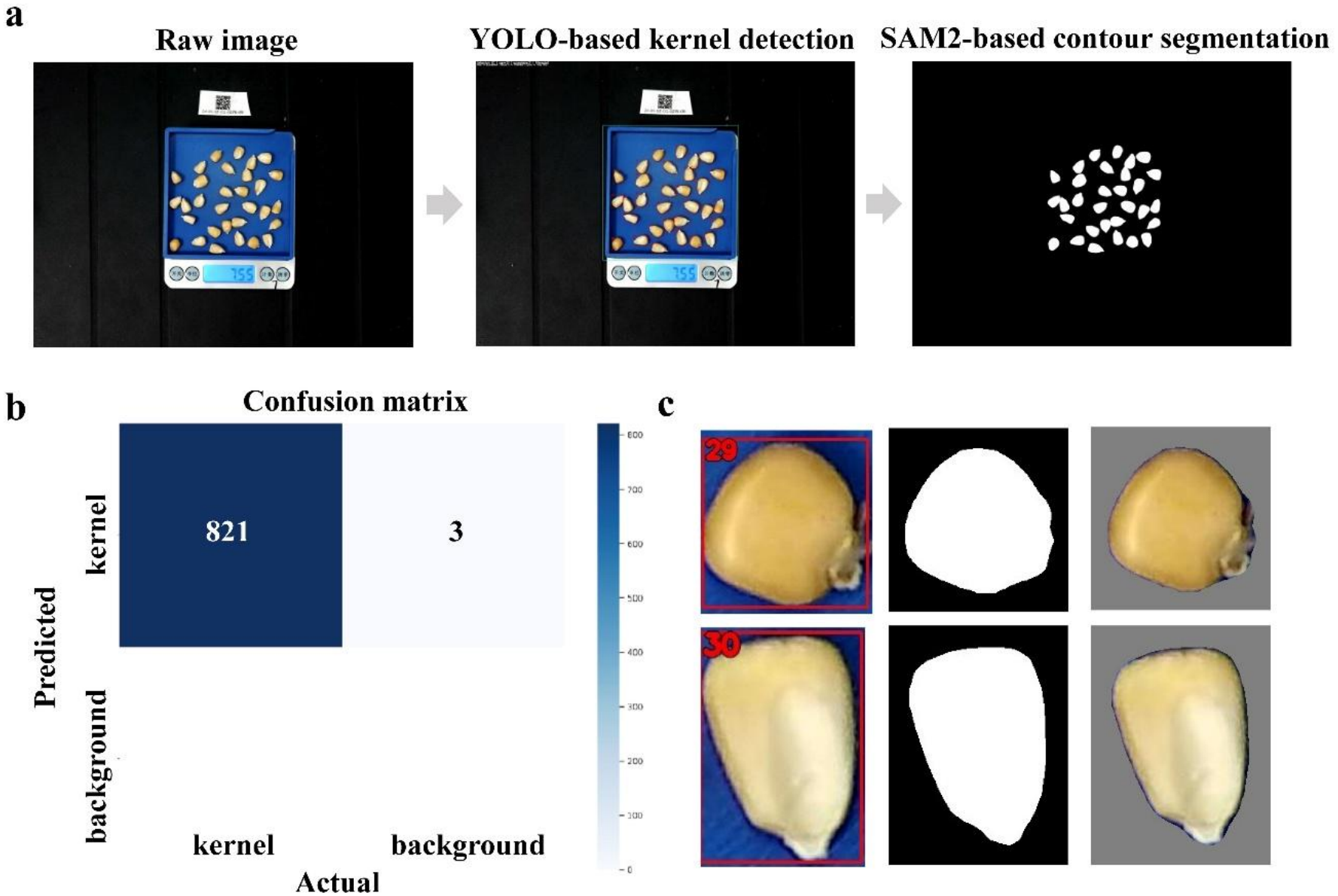
Kernel detection and contour segmentation. **(a)** Overall workflow of automated maize kernel detection and contour segmentation. Maize kernels are first detected from the raw image using a fine-tuned YOLOv11 model, followed by SAM2-based segmentation to generate pixel-level masks and precise contours for all detected kernels. **(b)** Confusion matrix of the fine-tuned YOLOv11 detection model. On the test set, 821 kernels were correctly detected (true positives), with only 3 background regions misclassified as kernels (false positives). **(c)** Qualitative examples of kernel detection and segmentation. Representative results are shown in three columns: bounding boxes (left), binary segmentation masks (middle), and extracted kernel contours overlaid on a uniform background (right) across diverse kernel morphologies.

We further evaluated the overall system performance in real-world operating conditions by assessing metadata recognition, kernel counting, and physical measurement accuracy (Supplementary Fig. S1). End-to-end recognition accuracy reached 96.80% for sample name and 96.00% for electronic balance readouts (Supplementary Fig. S1a). Automated kernel counts showed excellent agreement with manual counts, with *R*^2^ = 0.9997 (Supplementary Fig. S1b).

To validate physical measurement accuracy, five aligned kernels were measured manually with a calibrated ruler, providing reference total widths of approximately 40.5 mm and total lengths of approximately 64.5 mm (Supplementary Fig. S1c-d). Across representative samples, the distributions of automatically predicted maximum width and length closely matched those obtained from manual measurements, with comparable medians and interquartile ranges (Supplementary Fig. S1e-f). Linear regression further confirmed strong agreement between automated and manual measurements for maximum kernel width ( *R*^2^ = 0.9602 , Supplementary Fig. S1g) and kernel length (*R*^2^ = 0.9669, Supplementary Fig. S1h). Collectively, these results demonstrate that the integrated YOLO-SAM2 pipeline provides accurate kernel detection, reliable contour extraction, and high-fidelity quantitative measurements across diverse maize kernel morphotypes.

### 3.2 Robustness assessment of phenotype extraction under positional offsets

Minor positional variation during sample placement is unavoidable in high-throughput imaging. We therefore evaluated the robustness of the automated phenotyping pipeline under two types of spatial perturbation (Supplementary Fig. S3a): (i) local displacement, in which individual kernels were positioned at different locations within the imaging tray, and (ii) global displacement, in which the entire tray was shifted relative to the camera optical axis.

For each condition, geometric measurements of kernel length, maximum width, area ( *A* ), perimeter ( *P* ), and derived shape indices, including eccentricity and circularity (*C*) were compared with measurements obtained under centered baseline conditions (Supplementary Fig. S3b). Across both local and global displacement experiments, measurements remained closely aligned with the line of identity ( *y* = *x* ), with little scatter or systematic deviation. Correlation analyses showed strong agreement between centered and displaced measurements for all evaluated traits (*R*^2^ > 0.80). These results demonstrate that the combination of SAM2-based segmentation and morphological coordinate normalization effectively minimizes the influence of sample positioning and optical displacement, supporting consistent and reproducible phenotypic measurements across high throughput imaging experiments.

### 3.3 Kernel orientation prediction enables standardized shape analysis

To minimize rotational and translational variation introduced by random kernel placement during imaging, we trained a ResNet-18 model from scratch to predict the biologically defined crown-to-pedicel orientation of each kernel and establish a standardized morphological axis (Fig. 6, Supplementary Fig. S4, Supplementary Table S3).

**Fig. 6.**
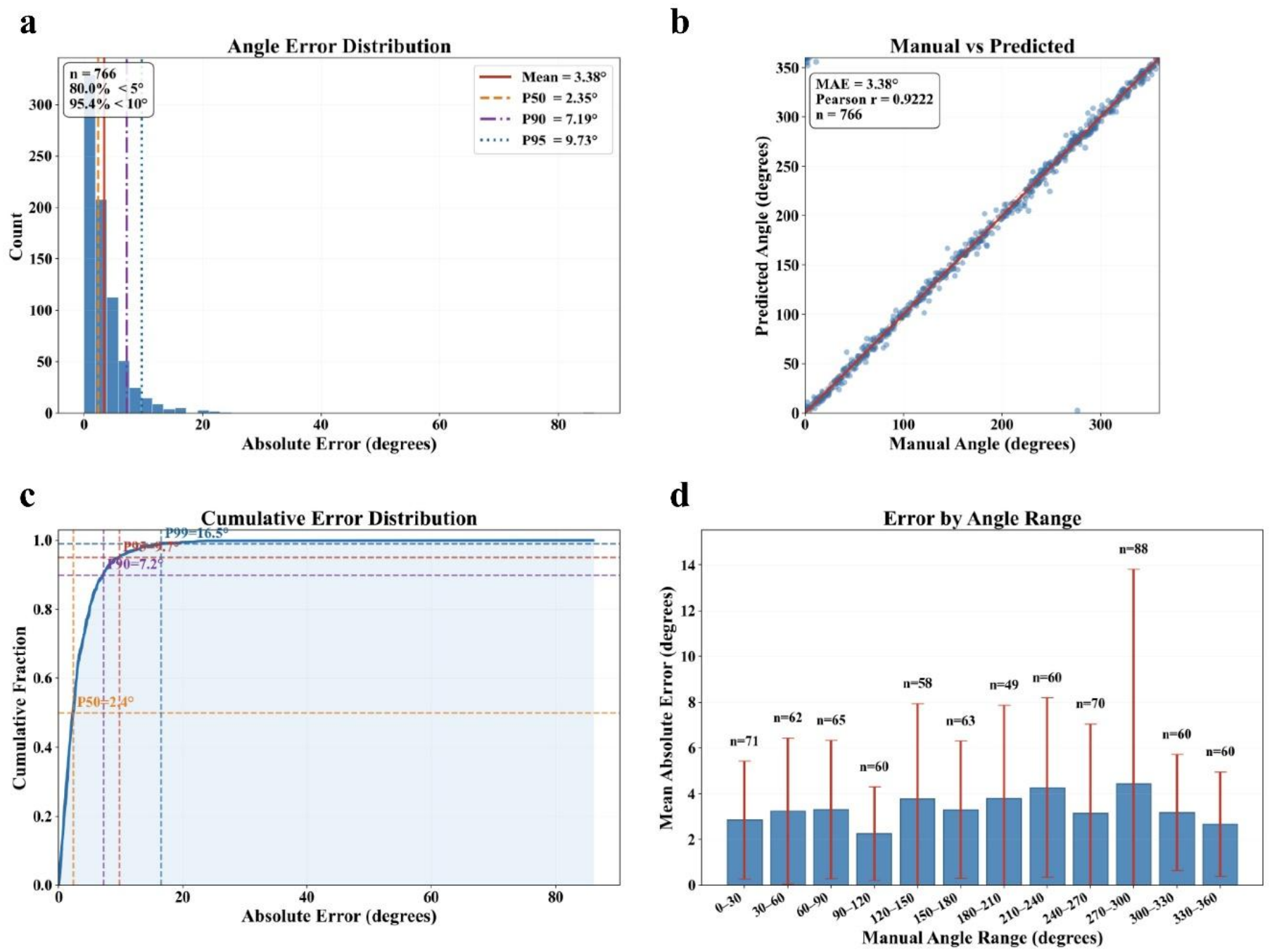
Performance evaluation of kernel orientation prediction. **(a)** Distribution of absolute prediction errors on the test set (n=766). The histogram depicts the distribution of absolute angular errors alongside the mean absolute error (MAE=3.38°) and key error percentiles (P50, P90, and P95), indicating the error thresholds containing 50%, 90%, and 95% of test samples, respectively. **(b)** Agreement between manually annotated and predicted kernel orientations. The scatter plot compares predicted angles against manual annotations, yielding an MAE of 3.38°, and a strong linear correlation (Pearson=0.9222). **(c)** Cumulative error distribution curve. The cumulative fraction of test predictions is plotted against the absolute angular error, illustrating the model accuracy under varying error tolerance thresholds. **(d)** Prediction performance across different manual angle intervals. MAE values and sample sizes (n) are evaluated across specified angular ranges, with error bars denoting standard deviations.

The model showed high angular prediction accuracy and robust performance on the independent test set (Fig. 6a–d). The distribution of absolute angular errors was tightly concentrated around zero, with a low mean absolute error (Fig. 6a). Percentile analysis further revealed that 50% (P50), 90% (P90), and 95% (P95) of test samples had absolute errors within 2.35^∘^, 7.19^∘^ , and 9.73^∘^ , respectively, indicating close agreement with manual annotations. Scatter plot comparison between predicted and manually annotated angles showed strong correspondence across the full angular range ( 0^∘^–360^∘^ ), with observations closely distributed around the identity line (MAE = 3.38^∘^, Fig. 6b). The cumulative error distribution also demonstrated that most predictions fell within small angular deviations (Fig. 6c). Importantly, MAE ( 0^∘^–30^∘^, 30^∘^–60^∘^, …, 330^∘^–360^∘^) remained consistently low across the evaluated angle intervals, indicating that model performance was not substantially affected by kernel orientation and that no major angular blind spots were present (Fig. 6d).

To further validate the necessity of deep regression for morphological axis identification, we benchmarked our ResNet-18 predictor against three widely used geometric heuristics (PCA major axis, Max-Feret, and minAreaRect) across the test set (Supplementary Fig. S5). Although the three geometric methods were evaluated without penalty for 180^∘^ crown-to-pedicel polarity inversions, our directed ResNet-18 model consistently achieved superior accuracy across the entire cumulative error distribution (Supplementary Fig. S5a). Stratified analysis across kernel aspect ratios (max/min Feret) revealed the fundamental vulnerability of purely geometric operators (Supplementary Fig. S5b, c). While PCA major axis and Max-Feret performed reasonably well on elongated kernels (aspect ratio 1.5–2.0, *n* = 182), their performance degraded severely as kernels became broader and more rounded. Specifically, in the low-aspect-ratio group (1.0–1.2, *n* = 239), the median angular errors of PCA major axis and Max-Feret surged to > 15^∘^, and minAreaRect exceeded 40^∘^ , whereas ResNet-18 maintained a low median error of < 4^∘^ (Supplementary Fig. S5b). More critically, when evaluating catastrophic orientation failures (angular error > 30^∘^), PCA major axis, Max-Feret, and minAreaRect failed on 34%, 31%, and 69% of kernels in the 1.0–1.2 aspect ratio group, respectively, with minAreaRect also failing on 23% of kernels in the 1.2–1.5 group. By contrast, ResNet-18 achieved virtually 0% catastrophic failure across all aspect ratio intervals (Supplementary Fig. S5c). Visual inspection of representative broad and near-isometric kernels confirmed that geometric heuristics are easily misled by lateral bulges, asymmetrical shoulders, or flat crowns, which frequently cause the estimated axis to align diagonally or orthogonally across the kernel width. Conversely, ResNet-18 leverages internal texture, embryo shading, and pedicel tip features to robustly anchor the true biological crown-to-pedicel axis (Supplementary Fig. S5d).

### 3.4 Construction of sample-level representative kernel shape profiles

Following alignment of individual kernel contours along the predicted morphological axis, we generated sample-level representative shape profiles (Profile*_S_*) to minimize the influence of intra-sample variations on phenotypic characterization. Although kernels from the same sample exhibited broadly consistent overall morphology, minor natural differences remained, primarily as localized contour fluctuations and minor variations in width. Importantly, the overall pattern of width distribution along the morphological axis remained highly consistent within each sample.

We therefore aggregated the individual kernel width functions using the median at each of the 100 standardized positions. This approach reduced stochastic edge variation while preserving the underlying morphological pattern, yielding a smooth and continuous sample-level profile (Fig. 4-II). The resulting profiles captured clear spatial variation in kernel width along the crown-to-pedicel axis, including crown expansion, the position of maximum width, and the degree and rate of basal tapering. Unlike conventional scalar measurements such as kernel length and maximum width, the 100-dimensional profile preserves the complete longitudinal distribution of kernel width, providing a more comprehensive representation of overall kernel geometry. Each sample was therefore represented by a continuous high-dimensional shape profile ( Profile*_S_* ) rather than a limited set of discrete indices.

### 3.5 Fine-scale morphological analysis reveals extensive kernel shape variation and its association with conventional measurements

Using the Z-score normalized 100-dimensional representative shape profiles ( Profile*_S_* ), we performed PCA to characterize population-level variation in kernel morphology (Fig. 7). The first two principal components (PC1 and PC2) explained 90.84% of the cumulative morphological variation, accounting for 80.25% and 10.59%, respectively (Fig. 7a). Although kernel shape was represented continuously across 100 longitudinal width positions, most of the observed morphological variation could be summarized by two major orthogonal dimensions. The PCA projection showed a continuous, unimodal distribution without obvious discrete subclusters. Most samples were concentrated near the origin, representing common kernel morphologies, whereas samples at the periphery represented more extreme phenotypic forms. To illustrate the boundaries of population-level variation, we identified the sample with the greatest Euclidean distance from the origin within each quadrant: 24-HN-859-02 (Quadrant I), 24-HN-585-01 (Quadrant II), 24-HN-760-13 (Quadrant III), and 24-HN-086-07 (Quadrant IV) (Fig. 7a, c).

**Fig. 7.**
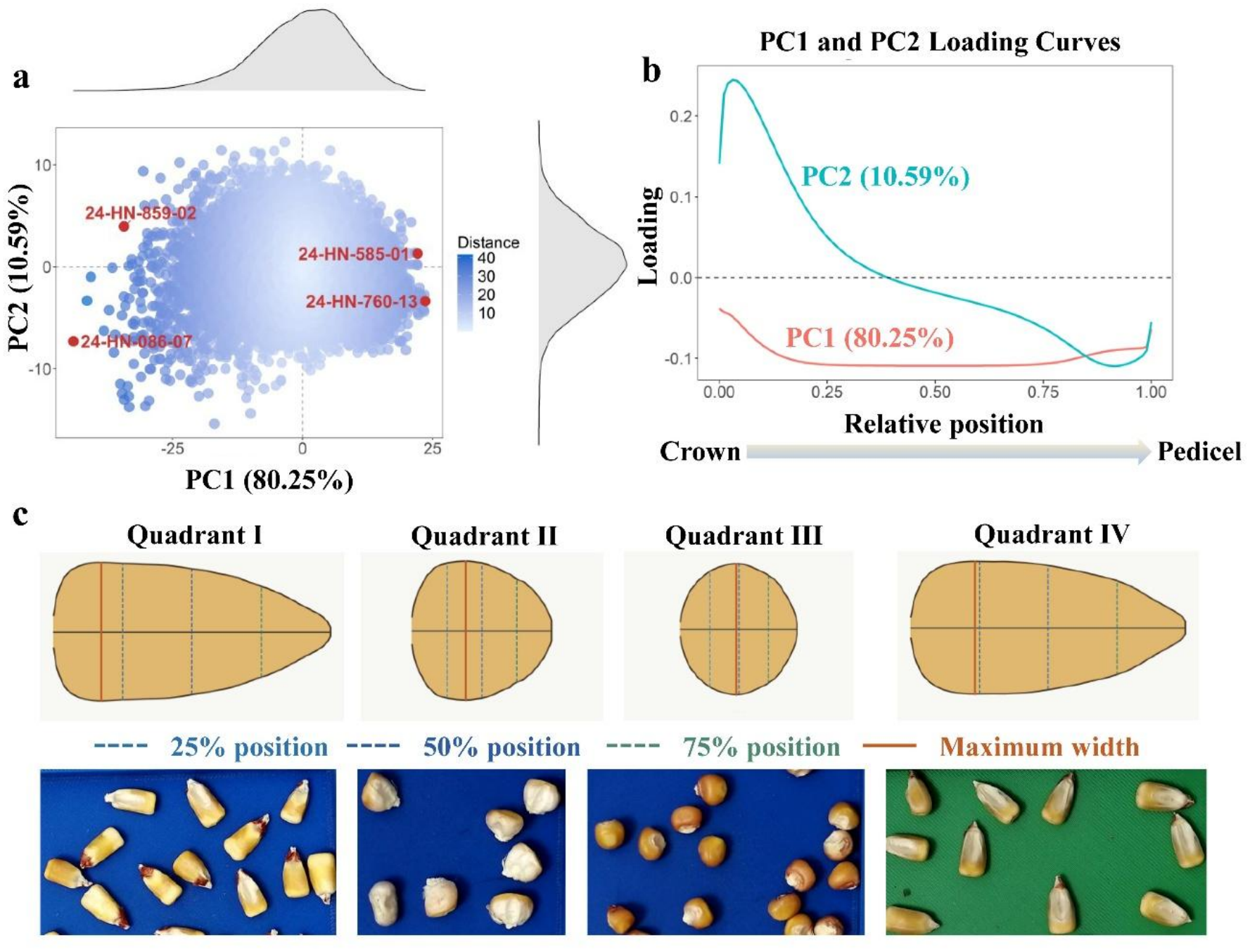
Principal component analysis of representative maize kernel shapes. **(a)** PCA score plot of representative kernel shapes reconstructed from median full-width profiles. Each plot point represents an individual maize sample, where the color gradient indicates the Euclidean distance from the origin in the PC1–PC2 space. Red plot points highlight extreme samples with the greatest Euclidean distances from the origin across the four quadrants. Marginal density plots summarize the sample distributions along PC1 and PC2. **(b)** Loading curves of PC1 and PC2 along the normalized morphological axis, illustrating the position-dependent contribution of local kernel width variations to each principal component. **(c)** Representative kernel images corresponding to the four extreme samples highlighted in panel (a), illustrating distinct kernel morphologies associated with each quadrant of the PCA space.

To determine how these high-dimensional shape representations relate to conventional kernel measurements, Pearson correlations were calculated between PC1-PC5 scores and six commonly measured traits: kernel length (*L*), maximum width (*W*_max_), area (*A*), perimeter (*P*), circularity (*C*), and aspect ratio (*L*/*W*_max_) (Supplementary Fig. S6 upper panel). As expected from PCA, the principal component scores were mutually orthogonal and therefore uncorrelated by construction, ( *r* = 0 ). PC1 showed a strong positive correlation with aspect ratio (*r* = 0.9573, *p* < 0.001), and strong negative correlations with maximum width (*r* = −0.6901, *p* < 0.001) and circularity (*r* = −0.902, *p* < 0.001). It was also positively correlated with length (*r* = 0.636, *p* < 0.001) and weakly with perimeter (*r* = 0.2207, *p* < 0.001), but showed little association with area ( *r* = −0.0486, *p* < 0.001 ). These relationships indicate that PC1 primarily represents a shape axis contrasting elongated, slender kernels with shorter, broader, and rounder forms rather than simply reflecting overall kernel size.

PC2 exhibited weak to moderate positive correlations with area (*r* = 0.2721, *p* < 0.001), perimeter (*r* = 0.32, *p* < 0.001), and maximum width (*r* = 0.2592, *p* < 0.001), but was only weakly associated with aspect ratio (*r* = −0.0668, *p* < 0.001). This suggests that PC2 captures a dimension of morphological variation related partly to kernel size and width distribution that is largely independent of the elongation captured by PC1. Together PC1 and PC2 therefore define the dominant linear axes of kernel shape variation in the population.

The spatial loading profiles provided further insight into the morphological basis of these components (Fig. 7b). PC1 loadings were consistently negative across the longitudinal axis, ranging from approximately (−0.04) at the crown tip to (−0.11) in the mid-to-basal region. This broadly uniform pattern indicates that PC1 reflects coordinated changes in kernel width across much of the longitudinal profile, consistent with its strong association with overall slenderness and width. In contrast, PC2 exhibited a pronounced spatial gradient: its loading increased to approximately (+0.24) near the crown ( ∼ 0.05 of the normalized axis), crossed zero at approximately 45% of the axis, and declined to around (−0.10) toward the pedicel. PC2 therefore primarily describes how width is redistributed between the apical and basal regions, distinguishing kernels with greater crown expansion from those with relatively greater basal width.

Representative accessions from the four PCA quadrants supported these interpretations (Fig. 7c). Accessions with high PC1 scores (Quadrants II and III) generally exhibited elongated and slender kernels, with maximum width located closer to the mid-section, whereas accessions with low PC1 scores (Quadrants I and IV) tended to be shorter, broader, or more rounded. PC2 further distinguished kernels according to their apical-to-basal width distribution: Quadrant I accessions exhibited pronounced crown expansion, with maximum width occurring near 25% of the normalized axis, whereas Quadrant IV accessions possessed relatively greater basal broadening and contrasting tapering patterns. Higher-order components (PC3–PC5) showed weak correlations with all traditional scalar traits (|*r*| < 0.20, *p* < 0.001), suggesting that they capture morphological variation that is poorly represented by standard measurements. Their loading patterns are consistent with fine-scale features such as localized contour curvature, crown expansion, and basal constriction gradients. Collectively, these results demonstrate that the 100-dimensional shape profiles capture both major morphological axes that correspond to familiar kernel traits and subtler spatial patterns that conventional measurements cannot adequately resolve.

### 3.6 *β*-Variational autoencoder identifies latent morphological traits beyond conventional measurements and reveals correlated nonlinear shape features

Although PCA effectively captures the major linear modes of kernel-shape variation, its orthogonal linear transformation limits its ability to represent complex non-linear deformations of kernel contours. We therefore applied a *β*-VAE to the 100-dimensional standardized kernel shape profiles (Profile*_S_*) to learn a compact five-dimensional latent representation (*z*_1_--*z*_5_) of higher-order morphological variation (Fig. 8a). The encoder comprised two convolutional layers that parameterized the latent mean (*μ*) and variance (*σ*^2^) vectors, while the decoder used two transposed convolutional layers to reconstruct the input profiles. Training loss stabilized rapidly without apparent overfitting and profiles reconstructed from the independent test set closely matched the ground-truth profiles (Supplementary Fig. S7), demonstrating that the five-dimensional latent space retained the essential geometric information contained in the original 100-dimensional profiles.

**Fig. 8.**
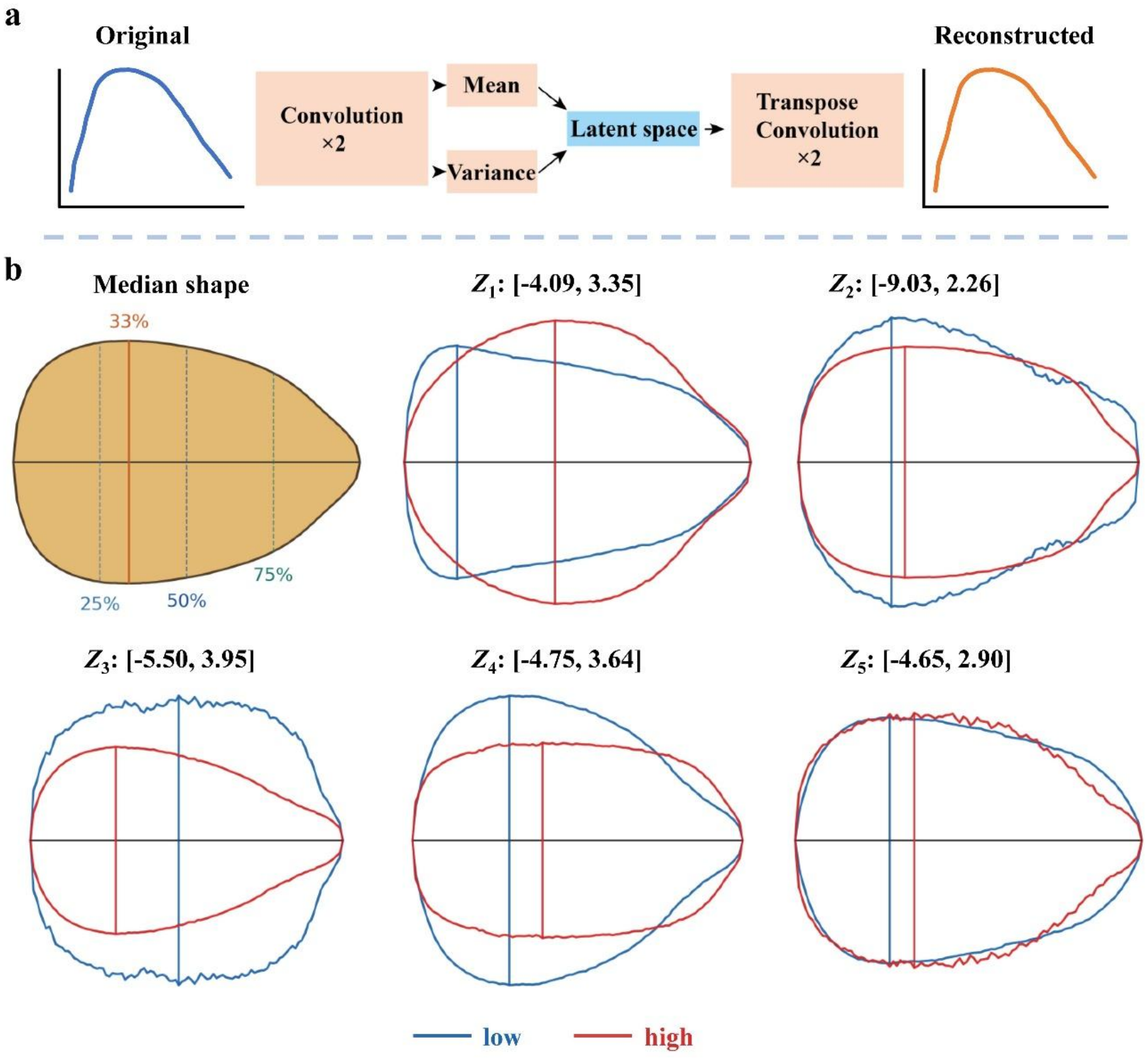
***β* -VAE-based latent representation learning and interpretation of maize kernel morphology. (a)** Overview of the *β*-VAE framework. Median full-width profiles are processed by an encoder consisting of two convolutional layers into a low-dimensional latent space parameterized by the mean (*μ*) and variance (*σ*^2^). Latent vectors are sampled and passed through a decoder with two transposed convolutional layers to reconstruct the 2D kernel shape. **(b)** Latent space traversal and reconstructed kernel shapes. (Top-left) Baseline average kernel shape reconstructed from the population median latent vector, with dashed lines marking 25%, 50%, and 75% relative lengths, and the solid orange line indicating the position of maximum width (33%). (Right and bottom) Latent traversals illustrating the morphological effects across five latent dimensions (*z*_1_--*z*_5_ ). For each dimension, reconstructed kernel shapes corresponding to low (blue) and high (red) values are overlaid with remaining variables fixed at their population medians. Vertical colored lines indicate the respective maximum width positions for low and high profiles.

To interpret the morphological information encoded by each latent dimension, we decoded the population-median latent vector to obtain a canonical kernel morphology (Fig. 8b). In this representative profile, the maximum width occurred at approximately 33% of the normalized crown-to-pedicel axis, with reference positions marked at 25%, 50%, and 75% of the relative length (Fig. 8b, top-left). We then performed one-dimensional latent traversals by varying each latent variable across its empirical range while fixing the remaining four dimensions at their population-median values. This approach allowed the morphological effect of each latent feature to be visualized independently. Unlike PCA components, the latent variables were not constrained to be orthogonal and consequently exhibited significant correlations with one another (Supplementary Fig. S6-lower panel), indicating that the learned representations capture coordinated and potentially nonlinear aspects of kernel morphology.

Traversal of the five latent dimensions revealed distinct but partially interacting morphological modes. *z*_1_ primarily governs overall kernel compactness and crown expansion (Fig. 8b). Increasing *z*_1_ transformed elongated, narrow kernels towards broader and more rounded morphologies, accompanied by changes in crown constriction. Its strong positive association with circularity (*r* = 0.69, *p* < 0.001) and negative associations with length ( *r* = −0.55, *p* < 0.001 ), aspect ratio ( *r* = −0.54, *p* < 0.001 ), perimeter (*r* = −0.45, *p* < 0.001), and area (*r* = −0.26, *p* < 0.001) further supported its role in transition between slender and compact morphotypes.

*z*_2_ primarily represented the distribution of width along the apical-basal axis, particularly pedicel tapering and crown width allocation. Increasing *z*_2_ shifted the position of maximum width toward the crown while accentuating basal tapering, producing a more wedge-shaped contour. Its moderate correlations with aspect ratio ( *r* = 0.55, *p* < 0.001 ), circularity ( *r* = −0.46, *p* < 0.001), length (*r* = 0.45, *p* < 0.001), and maximum width (*r* = −0.32, *p* < 0.001 ) indicate that this feature captures shape organization rather than simply overall size.

*z*_3_ represented a major elongation–roundness continuum and can be viewed as a non-linear deep counterpart to the dominant linear shape variation captured by PC1 . Decreasing *z*_3_ progressively transformed elongated kernels into shorter, more rounded forms, with aspect ratio approaching 1.0. Consistent with this interpretation *z*_3_ showed strong associations with aspect ratio (*r* = 0.89, *p* < 0.001), circularity (*r* = −0.87, *p* < 0.001), maximum width ( *r* = −0.67, *p* < 0.001 ), and length ( *r* = 0.56, *p* < 0.001 ). Its moderate positive correlation with *z*_2_ ( *r* = 0.58, *p* < 0.001 ), further suggests coordinated variation between kernel elongation and basal tapering.

*z*_4_ captured an additional aspect of longitudinal shape organization that could not be explained solely by overall size or elongation. Although its correlation with aspect ratio (*r* = 0.75, *p* < 0.001) and maximum width (*r* = −0.64, *p* < 0.001) partially resembled those of *z*_3_, its weaker association with circularity ( *r* = −0.49, *p* < 0.001 , compared to −0.87 for *z*_3_ ) indicated a distinct morphological role. Latent traversal showed that increasing *z*_4_ does not simply scale overall length; instead, increasing *z*_4_ primarily shifted the position of maximum width toward the upper crown while preserving a relatively smooth and extended contour, demonstrating that this feature encodes the spatial distribution of width rather than simple scaling of kernel dimensions. *z*_4_ also showed a positive correlation with *z*_3_ (*r* = 0.53, *p* < 0.001).

*z*_5_ captures subtle local contour geometry and fine-scale boundary curvature. Traversing this dimension produced relatively small changes in local edge curvature while largely preserving overall length and width proportions. Its moderate associations with circularity ( *r* = −0.38, *p* < 0.001), length (*r* = 0.25, *p* < 0.001), and perimeter (*r* = 0.20, *p* < 0.001) indicate that it captures morphological information that is only partially reflected by conventional geometric measurements. Notably, *z*_5_ showed its strongest negative inter-latent correlation with *z*_1_ (*r* = −0.47, *p* < 0.001), suggesting coordinated variation between local contour structure and global kernel compactness.

Overall, the *β*-VAE revealed five complementary latent morphological features that extend beyond conventional scalar measurements and PCA-derived linear axes. These features captured both global properties, such as elongation and compactness, and spatially localized characteristics, including crown expansion, basal tapering, width redistribution, and contour curvature. Their non-orthogonal relationships further indicate that maize kernel morphology is structured by coordinated combinations of traits rather than a set of independent dimensions.

### 3.7 An interactive GUI software for result visualization, quality control, and exploratory analysis

To facilitate intuitive inspection, quality control, and downstream analysis of high-throughput phenotyping results, we developed a dedicated cross-platform interactive desktop GUI software package accompanying the MKProfiler backend system. The software provides an integrated workflow linking phenotypic results, computational processing, and researcher review (Fig. 9a), thereby supporting data traceability and efficient manual validation. The main interface adopts a three-panel layout (Fig. 9b), comprising a searchable sample list on the left, an interactive image viewer showing reconstructed kernel contours and predicted morphological axes in the center, and a quantitative measurement table with sample metadata on the right. The image viewer and data table are synchronously linked, allowing users to select individual kernels and rapidly identify potential phenotypic outliers.

**Fig. 9.**
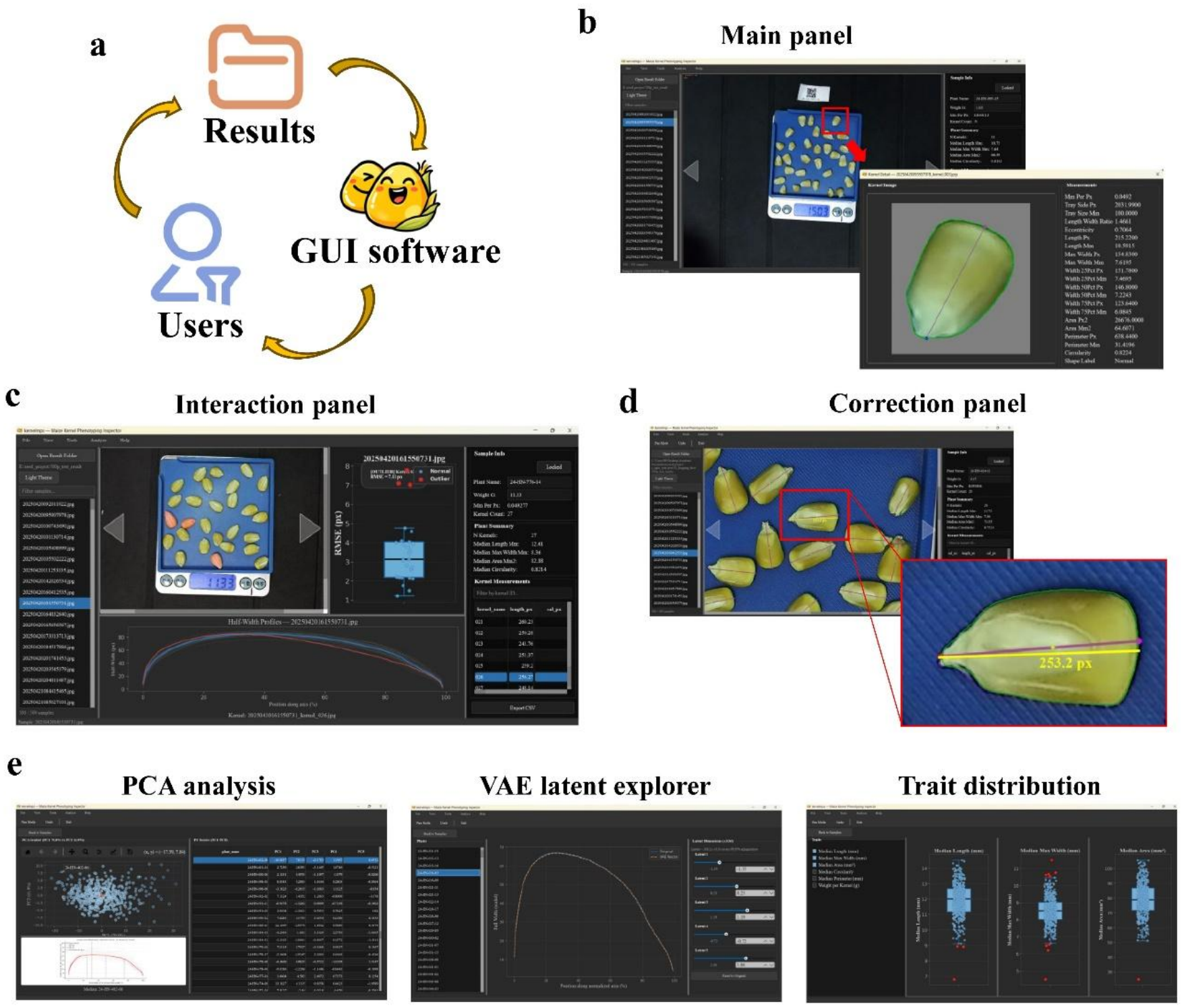
GUI and core functional modules. **(a)** Overall operational workflow of the GUI software. Upon loading pipeline outputs, users can seamlessly browse phenotypic traits, verify automated predictions, and perform interactive statistical analysis. **(b)** Main visualization panel. Displays the original sample image overlaid with basic information, including the sample information, kernel detection results, conventional phenotypic measurements, and processing status. **(c)** Interactive inspection panel. Enables real-time evaluation of individual kernels while dynamically displaying corresponding full-width profiles and individual phenotypic metrics for cross-verification. **(d)** Manual correction panel. Provides interactive tools for manual adjustment of kernel length when necessary, enabling correction of occasional measurement errors. **(e)** Analysis panel. Provides comprehensive analytics, including PCA, *β*-VAE latent feature analysis, and phenotypic trait distribution modeling.

To support detailed result inspection and error correction, the GUI software integrates two core operational modules:

**(i). Interactive inspection module:**

Enables individual-kernel morphology inspection by visualizing their 2D full-width profiles. The population-level median profile is dynamically overlaid in blue as a reference baseline. Hovering over a profile curve automatically highlights the corresponding kernel contour and morphological axis in the image viewer (Fig. 9c).

**(ii). Manual calibration and correction module:**

Provides interactive annotation tools to manually adjust kernel length when necessary, providing a mechanism for correcting occasional errors caused by segmentation failures, touching kernels or severely damaged specimens (Fig. 9d).

For exploratory analysis, the GUI software provides three additional modules (Fig. 9e):

**(i). PCA analysis module:**

Renders an interactive PC1 vs. PC2 scatter plot displayed alongside a structured data table. Hovering over any scatter point immediately reveals sample identity, corresponding profile metrics, and underlying metadata.

**(ii). VAE latent explorer:**

Features an interactive latent space traversal engine. Users can manipulate five continuous sliders corresponding to the learned latent variables *z*_1_--*z*_5_ to perform real-time generative kernel shape reconstruction, enabling direct visualization of how each latent feature influences morphology.

**(iii). Trait distribution module:**

Displays interactive box-and-swarm plots summarizing population-level distributions of conventional morphological measurements including median length, maximum width, and area values for selected samples are highlighted dynamically, allowing users to compare individual phenotypes with the broader population distribution.

## 4. Discussion

### 4.1 High-throughput automated analysis provides a scalable solution for large-scale maize kernel phenotyping

In this study, we established an automated, high-throughput phenotyping framework tailored for large-scale maize kernel morphometry. The pipeline processed 15,278 ear-level images comprising 386,386 individual kernels in approximately 70 hours, enabling end-to-end kernel detection, zero-shot instance segmentation, orientation normalization, and continuous shape profiling with minimal manual intervention. Beyond substantially reducing the labor and time required for conventional phenotyping, the framework extends kernel characterization beyond low-dimensional scalar measurements by generating standardized 100-dimensional continuous full-width profiles (Profile*_S_*) and biologically meaningful latent representations at a population scale. These capabilities demonstrate the feasibility of applying deep learning-based phenotyping to large germplasm collections while retaining fine-scale information on kernel morphology.

Compared with existing plant phenotyping platforms, our framework offers greater robustness under challenging imaging conditions while maintaining the scalability required for large germplasm collections. Conventional software such as SmartGrain relies primarily on color thresholding (e.g., *L*^∗^*a*^∗^*b*^∗^ color space) together with heuristic geometric rules for contour extraction. These approaches can be sensitive to dense kernel packing, mutual shading, boundary overlap, and localized embryo discoloration which may lead to incomplete contours or failed object recognition. Micro-computed tomography (micro-CT), although capable of providing high-resolution 3D anatomical information, is substantially more resource-intensive and time-consuming, making it impractical for phenotyping tens of thousands of samples at population scale.

By integrating YOLOv11 detection with SAM2 instance segmentation, our framework reduces reliance on background illumination and manually defined contrast thresholds, improving the separation of individual kernels in dense and partially overlapping arrangements. Crucially, our orientation benchmark experiments (Supplementary Fig. S5) further demonstrate that replacing conventional geometric heuristics (such as PCA major axis, Max-Feret, or minAreaRect used in traditional seed analysis tools) with a supervised deep regression network is indispensable for maize kernel morphometry. Because nearly one-third of natural maize kernels in diverse populations exhibit low aspect ratios (1.0–1.2) where geometric major axes frequently flip toward the lateral breadth or diagonal corners, relying on heuristic axes would introduce severe alignment artifacts and corrupt downstream shape profiling. In addition to achieving high detection performance, the pipeline maintained consistent end-to-end accuracy on real-world agricultural datasets, confirming its reliability for routine, large-scale maize kernel phenotyping.

### 4.2 Maize kernel morphology: from discrete scalars to continuous shape characterization

Principal component analysis of the 100-dimensional shape profiles (Profile*_S_*) revealed that the first two principal components (PC1 and PC2) explained 90.84% of total morphological variation across 15,278 samples, revealing a highly continuous spectrum of kernel shape. From a developmental perspective, this strong concentration of morphological variance (>90% within two orthogonal dimensions) suggests that, despite the high dimensionality of the shape representation, kernel morphology is governed by coordinated developmental and genetic constraints rather than independent variation across all 100 positions. Kernel expansion within the ear is physically compressed by adjacent kernels and tightly dictated by genetic architecture. This finding is consistent with previous contour-based phenotyping studies, showing that high-dimensional profiles can capture subtle differences in symmetry, tapering and regional width that are not adequately described by simple bounding box dimensions (Miller et al., 2017). Conventional measurements such as length, width and area summarize overall dimensions but largely discard information about how width is distributed along the kernel. In contrast, our approach represents kernel width as a continuous 100-dimensional profile aligned to the biologically defined morphological axis, allowing localized features to be quantified directly. These include the position of maximum width (Pos_MaxWidth_), the degree of crown expansion and the rate of basal constriction (Supplementary Fig. S8). Therefore, the framework preserves spatial information that is lost when kernel morphology is reduced to a small set of scalar measurements.

Mathematical shape descriptors, including Elliptic Fourier Descriptors (EFD) (Eguchi and Ninomiya, 2008; Kuhl and Giardina, 1982; Williams et al., 2013) and Functional Principal Component Analysis (FPCA) (Hall et al., 2006; Wang et al., 2016), provide powerful approaches for compressing complex biological shapes. However, the resulting coefficients are generally abstract and do not necessarily correspond to specific spatial positions along a biologically meaningful axis, which can complicate their biological interpretation. In contrast, our pipeline integrates deep-learning-based detection, SAM2 instance segmentation, and automated morphological orientation normalization to generate spatially aligned profiles in which each dimension has a defined position along the crown-to-pedicel axis. This facilitates direct interpretation of shape variation in terms of specific regions of the kernel.

The resulting representation also provides potentially informative phenotypic targets for crop improvement and breeding for ideotype architecture. Kernels with similar length, maximum width, and projected area may nevertheless differ substantially in the longitudinal position of their maximum width (Pos_MaxWidth_) or in the rates of apical expansion and basal tapering. Such differences would be invisible to conventional scalar measurements but are captured by the continuous profiles and their principal components, particularly PC2. Because kernel geometry influences how kernels occupy and contact space on the ear, these spatially resolved traits may also have implications for kernel packing, ear architecture, and associated processes such as drying and susceptibility to ear-associated pathogens (Brooking, 1990; Maiorano et al., 2009). Therefore, continuous 2D shape profiling refines maize kernel phenotyping beyond isolated geometric measurements toward a spatially resolved representation of morphological variation, providing a richer basis for genetic analysis and breeding.

### 4.3 *β*-variational autoencoders reveal nonlinear latent-space features beyond traditional measurements

The *β*-VAE framework provides two complementary, methodologically superior insights over standard linear decomposition. First, unlike the rigid, orthogonal axes enforced by PCA, *β* -VAE captures non-orthogonal, biologically correlated representations. During kernel development, traits such as spatial expansion, crown rounding, and basal tapering are not independent modules but are coordinately regulated during grain fill. The significant inter-latent correlations learned by *β* -VAE such as the co-variation between elongation (*z*_3_) and pedicel tapering (*z*_2_) faithfully reflect this integrated morphogenesis, whereas PCA forcibly decomposes such coordinated growth into independent linear factors, potentially obscuring developmental linkages.

Second, *β* -VAE decodes spatially localized geometric features that remain inaccessible to global bounding-box metrics. While *z*_1_ and *z*_3_ mirror macro-scale properties like compactness and elongation, dimensions such as *z*_2_ and *z*_5_ isolate fine-scale regional variations along the normalized kernel morphological axis. Specifically, perturbation analyses demonstrate that *z*_1_ preferentially governs apical crown fullness, whereas *z*_5_ selectively modifies contour curvature in the lower kernel half while leaving gross length and width unchanged. Exhibiting weak correlations with all conventional measurements ( |*r*| ≤ 0.38 ), *z*_5_ captures a previously unrecognized morphological dimension reflecting the developmental balance between apical expansion and basal constriction that has largely escaped traditional manual phenotyping.

These findings reinforce unsupervised generative modeling as a transformative strategy for trait discovery. Recent studies underscore the biological validity of autoencoder-derived phenotypes, demonstrating higher heritability than hand-crafted measurements in wheat (Song et al., 2026), superior yield prediction through disentangled genotype–environment embeddings in maize (Powadi et al., 2024), and robust multi-task genomic selection across environments (Zhao et al., 2025). By providing a spatially resolved and biologically realistic decomposition of 2D kernel contours, our *β*-VAE architecture establishes a novel paradigm for mapping fine-grained morphological traits to underlying genetic architectures.

### 4.4 Limitations and future perspectives

While this study establishes an automated, high-dimensional maize kernel phenotyping pipeline and uncovers non-linear kernel shape variations beyond traditional scalar metrics, it also opens promising avenues for future multidisciplinary research. First, our analysis is based on 2D projections, whereas maize kernels are inherently three-dimensional. Although median profile aggregation reduces variation caused by individual kernel positioning and contour noise, features such as kernel thickness, crown denting, and dorsal–ventral volume cannot be fully captured from a single view. Future work could integrate high-throughput multi-view imaging, stereo reconstruction, or micro-CT with 3D point-cloud architectures such as PointNet and PointNet++ (Charles R. Qi et al., 2017; Charles Ruizhongtai Qi et al., 2017) to expand the current 2D shape representation into a comprehensive 3D morphological framework.

Second, this study primarily characterized external contour geometry along the kernel morphological axis. Integrating complementary phenotypic modalities such as pericarp color, endosperm texture, embryo anatomical ratios, and internal structure or density, could provide a more comprehensive representation of kernel phenotype. Multimodal integration may enable the joint analysis of external morphology and internal composition within a unified digital seed phenotype.

Finally, the latent features identified by the *β*-VAE were interpreted primarily from their morphological relationships and reconstruction behavior. Establishing their genetic and biological basis is therefore an important next step. Estimating heritability and integrating these latent phenotypes with genome-wide association studies (GWAS), quantitative trait locus (QTL) mapping, and genomic prediction could determine whether features such as maximum-width position, crown expansion, and basal tapering have distinct genetic architectures. Such integration would move the framework from phenotypic representation and discovery toward genetically interpretable trait dissection, potentially enabling the identification of loci and candidate genes underlying fine-scale kernel morphology and facilitating their application in precision maize breeding.

## 5. Conclusion

In this study, we first established a low-cost imaging platform for large-scale kernel image acquisition, followed by the development of MKProfiler, an automated, high-throughput backend phenotyping system that addresses long-standing challenges in large-scale maize kernel morphometry. By integrating end-to-end target detection, zero-shot instance segmentation, automated orientation normalization, continuous profile modeling, and unsupervised latent representation learning, the system successfully processed 15,278 ear-level images comprising 386,386 individual kernels within 70 hours. This work yields a population-scale phenotypic dataset, achieving standardized, high-precision trait extraction with minimal human intervention.

Methodologically, MKProfiler drives a paradigm shift in seed morphometry from conventional “discrete scalar measurements” to “continuous, spatially resolved shape profiling.” By establishing a standardized coordinate system aligned with the kernel morphological axis, complex 2D contours were converted into 100-dimensional continuous full-width profiles (Profile*_S_* ). This continuous representation quantifies spatial shape variations—including maximum width position, crown expansion, and pedicel tapering—that are missed by standard bounding-box measurements. Furthermore, *β*-VAE models these non-linear contour deformations within a 5D latent space ( *d*_latent_ = 5 ), revealing non-orthogonal, biologically correlated morphometric features and localized boundary curvature patterns.

Overall, the system established in this study spans detection, segmentation, orientation normalization, high-dimensional profile construction, and deep latent feature discovery, providing a robust and scalable toolkit for grain morphometrics. Supported by the user-friendly interactive GUI software package, the MKProfiler backend system is readily extensible to other major crops such as sorghum, wheat, and soybean. By bridging computer vision, generative artificial intelligence, and quantitative plant biology, this framework establishes a foundational infrastructure for dissecting the genetic architecture of seed morphology, evaluating germplasm diversity, and accelerating data-driven precision breeding.

## CRediT authorship contribution statement

**Changqing Guo:** Writing – original draft, Visualization, Validation, Software, Methodology. **Revocatus Bahitwa:** Writing – review & editing, Writing – original draft, Visualization, Validation, Software, Methodology. **Linlin Zhu:** Data curation, Investigation, Validation. **Zhuojun Wang:** Data curation, Investigation, Validation. **Qiuying Yu:** Data curation, Software, Validation. **Shaoqi Fan:** Methodology. **Abdul Ali Azam:** Data curation. **Yiheng Qian:** Data curation. **Mingchi Xu:** Data curation. **Luyuan Yang:** Data curation. **Xiaoran Chen:** Data curation. **Hai Wang:** Writing – review & editing, Supervision, Project administration, Methodology, Funding acquisition, Conceptualization.

## Declaration of competing interest

The authors declare that they have no known competing financial interests or personal relationships that could have appeared to influence the work reported in this paper. We declare that we have not used any AI-generated content (AIGC) tools.

## Acknowledgment

This work was supported by the National Key Research and Development Program of China (grant no. 2022YFD1201800), Chinese Universities Scientific Fund (grant no. 202615056310) and the 2115 Talent Development Program of China Agricultural University.

## Supplementary Material

Please refer to the supplementary figures and tables.

## Data availability

The source code and packages are available at https://github.com/ChangQGuo/MKProfiler. The model weights used in this study, along with a portion of the test dataset and the results are available at https://huggingface.co/datasets/648121844Gg/MKProfiler_v1.0.

## Supplemental information legends

Table S1. **Agronomic traits and available parental information for the 61 maize germplasm accessions used in this study, including hybrids, inbred lines, and local landraces.**

Table S2. **Comprehensive summary of model architectures, training configurations, and optimization hyperparameters across the computational framework.**

Table S3. **Detailed performance metrics of the ResNet-18 orientation prediction model across individual test samples (n = 766).**

**Fig. S1.**
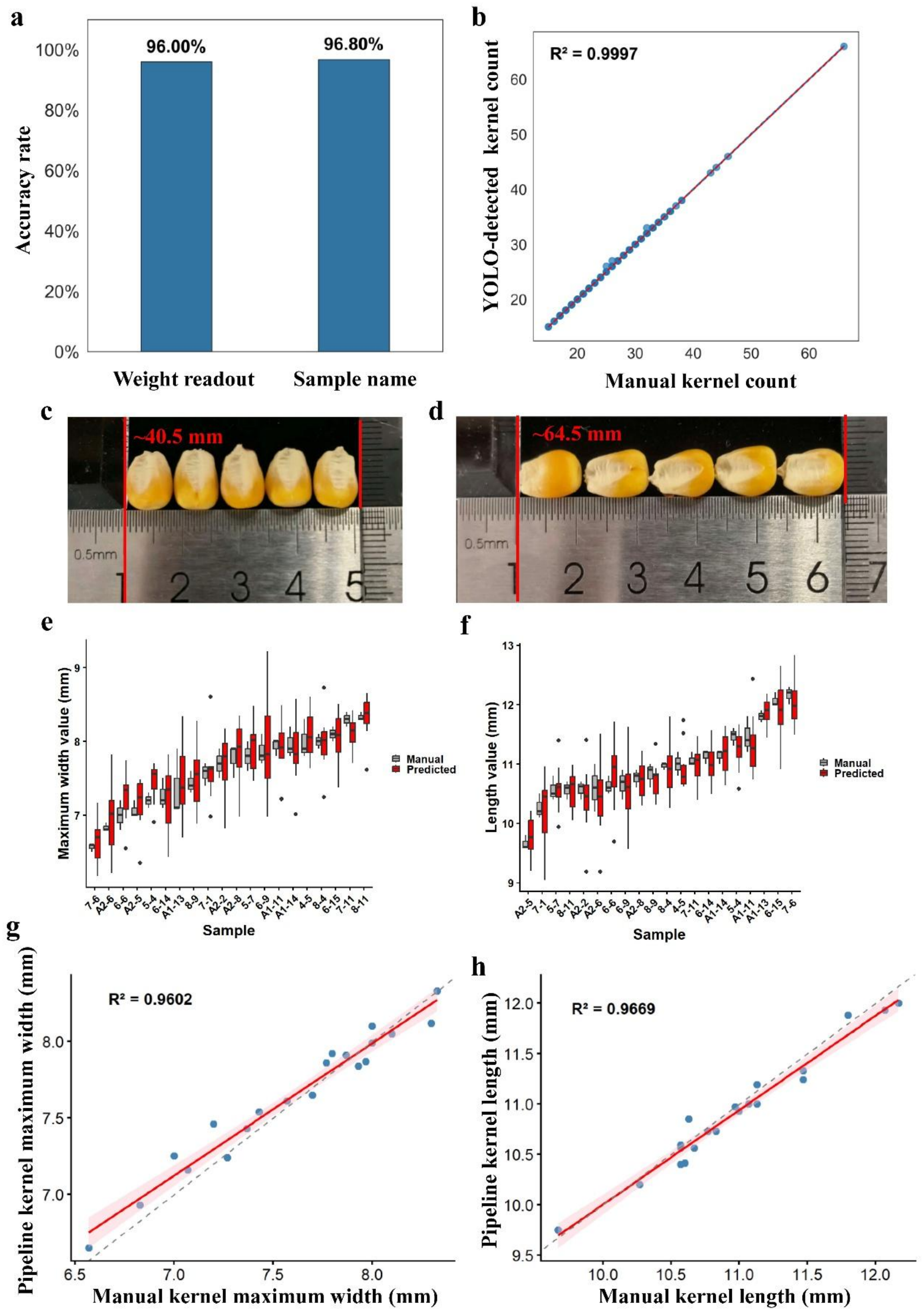
Validation of phenotypic measurements. **(a)** Recognition accuracy of electronic balance weight readouts and sample name. Bar plot showing the automated recognition accuracy for weight readouts (96.00%) and OCR-based sample name (96.80%). **(b)** Linear regression analysis between YOLO-detected and manually counted kernel counts (*R*^2^ = 0.9997). **(c, d)** Representative manual physical measurements of kernel dimensions using a calibrated ruler. **(c)** Total width (∼40.5 mm) and **(d)** total length (∼64.5 mm) measured across five aligned kernels to establish physical ground truth. **(e, f)** Comparison between manually measured (grey boxplots) and automated pipeline-predicted (red boxplots) kernel dimensions across representative samples, evaluating **(e)** maximum width and **(f)** length. **(g)** Linear regression analysis between automatically predicted and manually measured maximum kernel widths ( *R*^2^ = 0.9602 ). **(h)** Linear regression analysis between automatically predicted and manually measured kernel lengths (*R*^2^ = 0.9669).

**Fig. S2.**
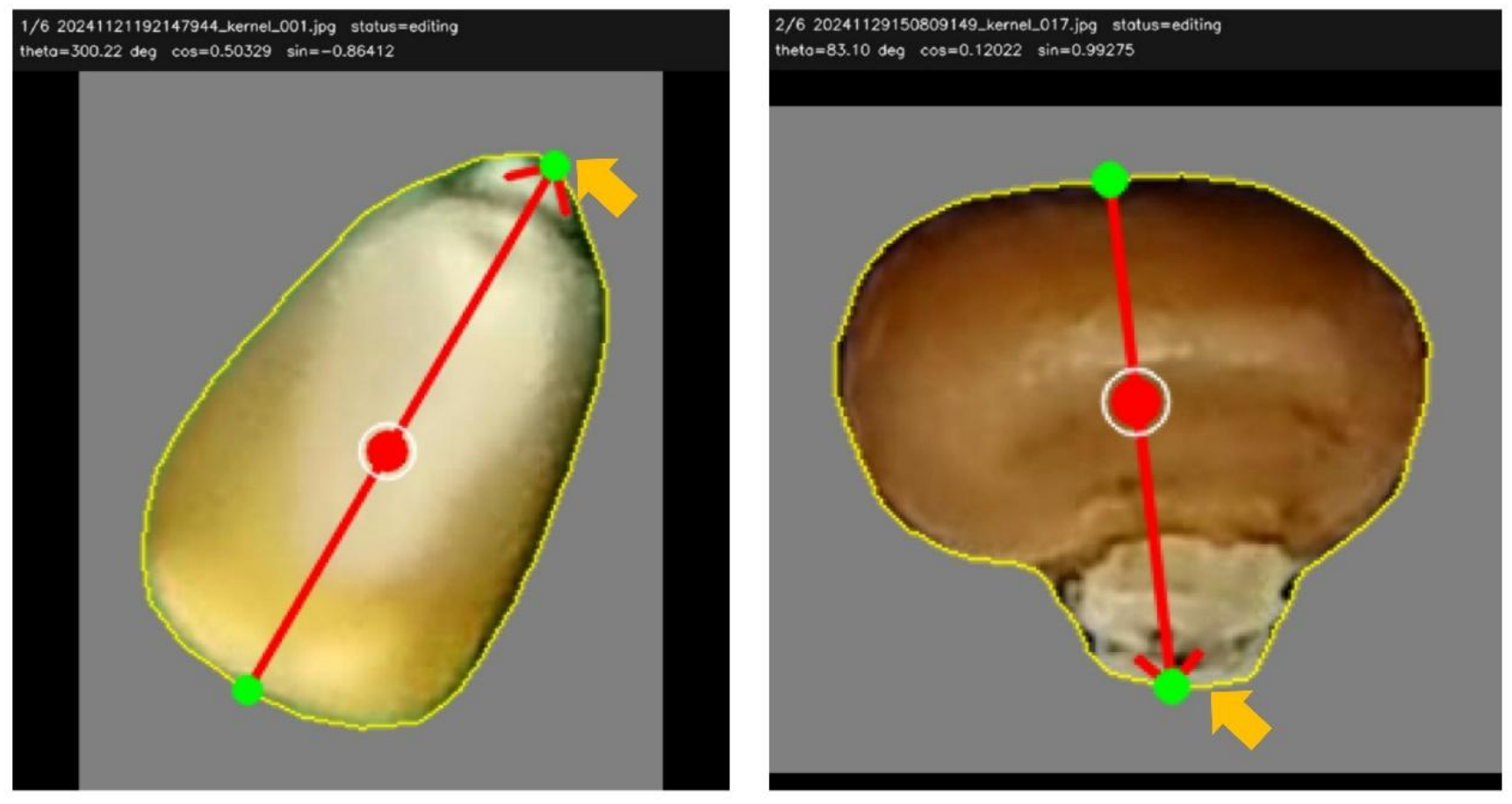
Manual annotation protocol for kernel orientation ground truth. Demonstration of the semi-automated orientation labeling protocol on representative maize kernels with distinct shapes and orientations. Based on the binary mask generated by instance segmentation (yellow outline), the tool automatically computes the geometric centroid (central red dot with a white ring) and the principal morphological axis (red line connecting two terminal green points). The user uniquely resolves the 360^∘^ orientation ambiguity by clicking near the kernel tip (indicated by the yellow arrow), which anchors the direction vector and automatically logs the angular parameters, including the angle in degrees (*θ*) as well as its directional vector components (cos *θ* , sin *θ*).

**Fig. S3.**
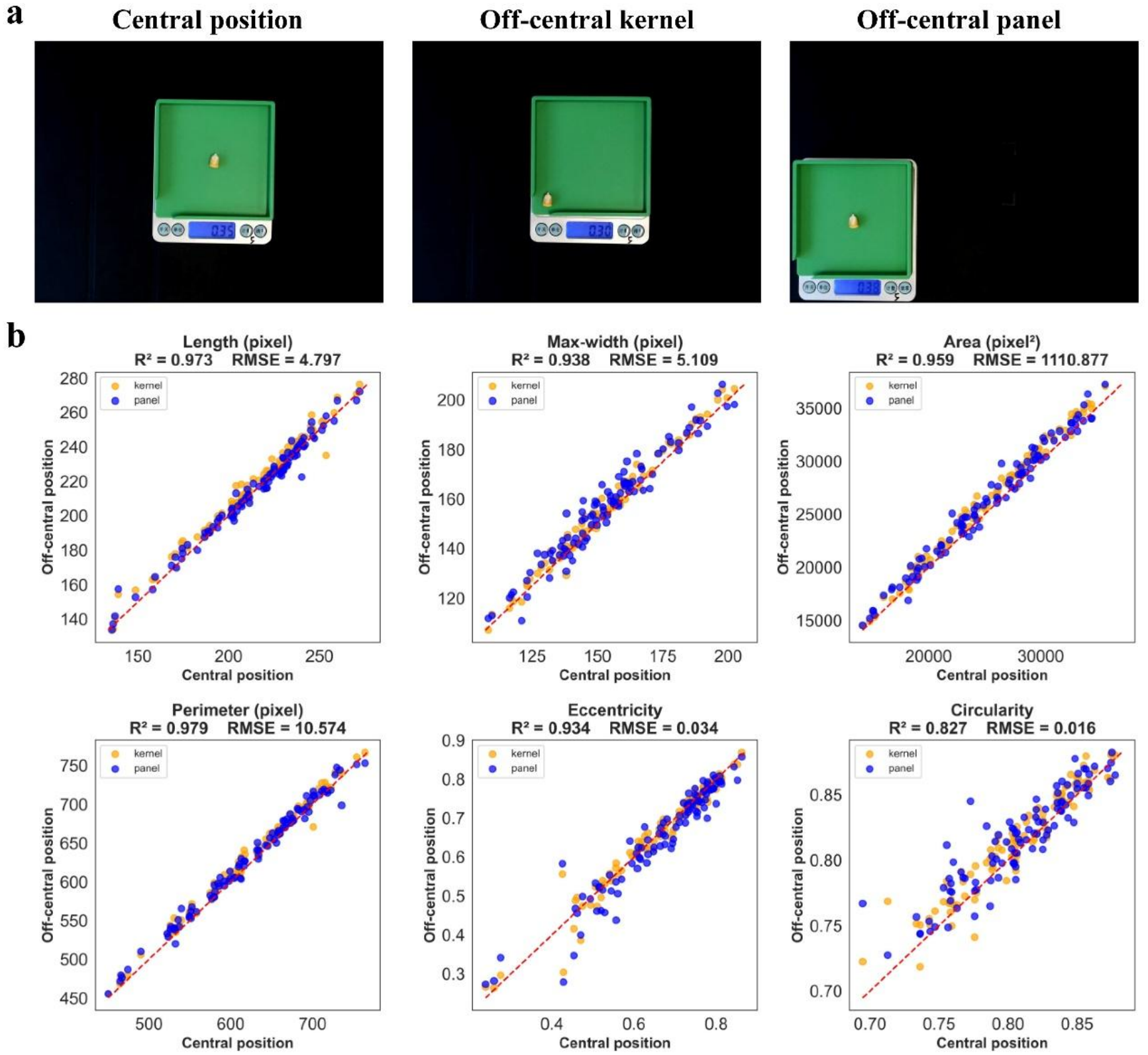
Evaluation of measurement robustness under varying kernel placement conditions. **(a)** Representative maize kernel images acquired under three placement conditions: central position (left), off-central kernel within the panel (middle), and off-central panel within the imaging region (right). **(b)** Comparison of phenotypic measurements between off-central and central placement conditions. Measurements obtained at the central position serve as reference values. Linear regression analyses were evaluated for six traits: length, maximum width, area, perimeter, eccentricity, and circularity. Yellow and blue dots represent off-central kernel and off-central panel conditions, respectively. The coefficient of determination (*R*^2^) and root mean square error (RMSE) are provided for each trait to demonstrate high measurement stability across different spatial locations

**Fig. S4.**
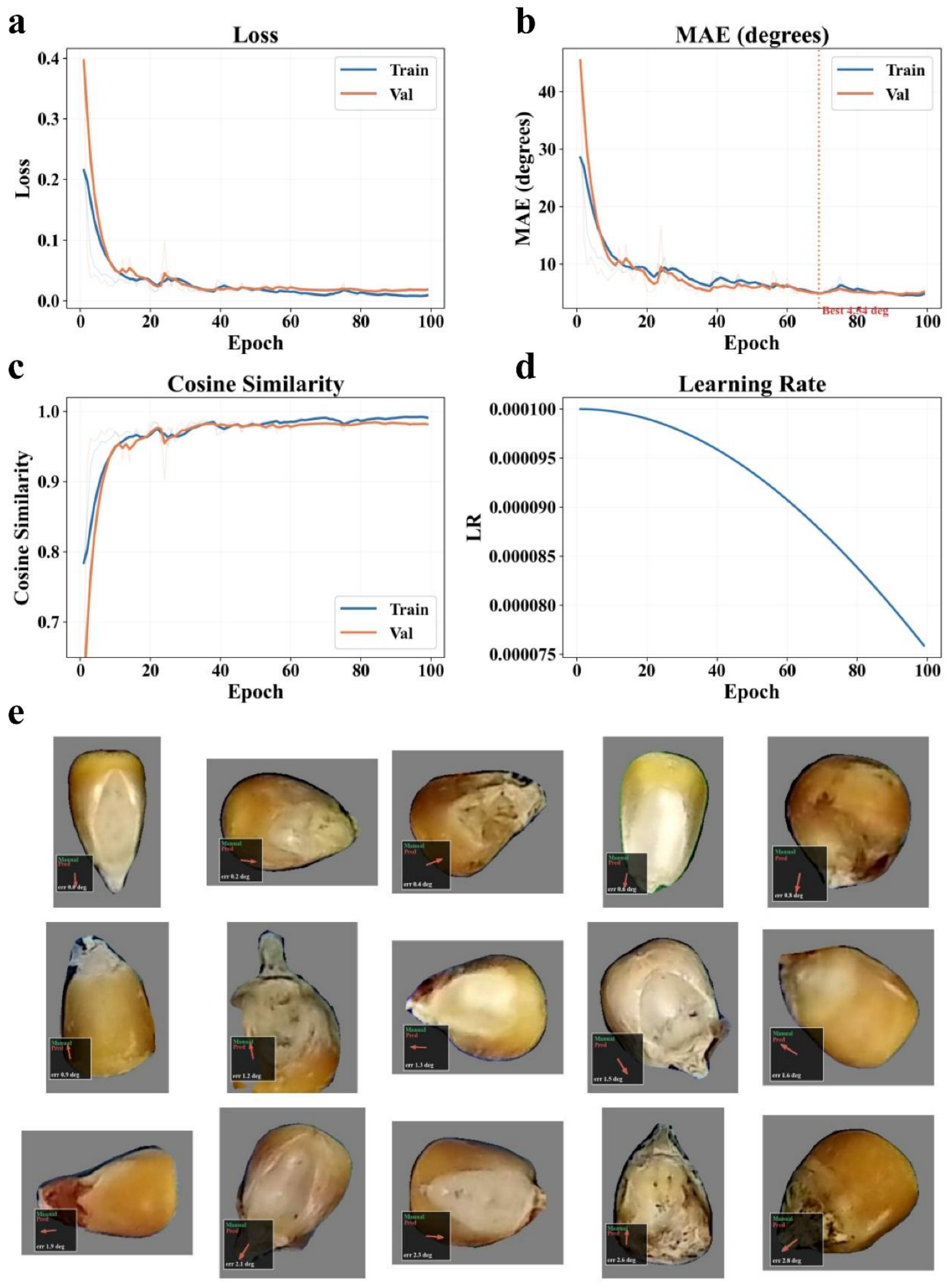
Training dynamics, convergence performance, and visual prediction results of the ResNet-18 kernel orientation prediction model. (a–d) Training and validation performance curves across 100 epochs, including loss convergence (a), mean absolute error (MAE in degrees) with the optimal validation checkpoint highlighted (Best validation MAE≈4.64°) (b), cosine similarity trajectory between predicted and ground-truth direction vectors (c), and the corresponding learning rate decay schedule (d). (e) Qualitative visual evaluation of predicted kernel orientations across 15 representative maize kernels with diverse shapes, colors, and textures. Insets at the bottom-left corner of each kernel crop display the predicted (red arrow) versus manual ground-truth (green arrow) direction vectors, accompanied by the precise angular error (err).

**Fig. S5.**
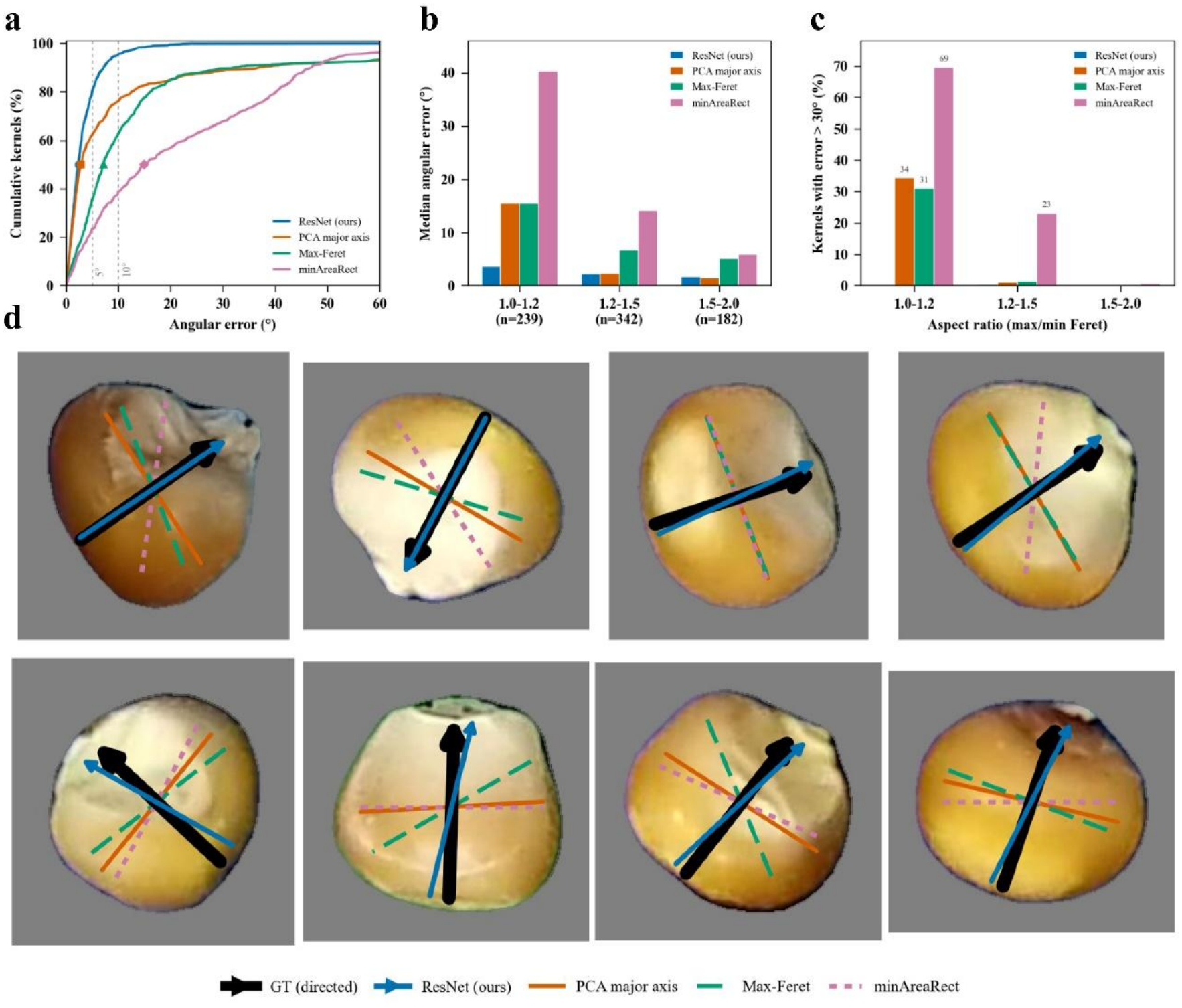
Benchmark comparison between the ResNet-18 orientation prediction model and conventional geometric heuristic methods on the test set ( *n* = 766 ). (a) Cumulative distribution curves of angular error ( ^∘^) comparing our directed ResNet-18 model against undirected geometric baselines, including PCA major axis, maximum Feret diameter (Max-Feret), and minimum area bounding rectangle (minAreaRect). Vertical dashed lines mark the 5^∘^ and 10^∘^ error thresholds, and solid symbols indicate the median (50%) error for each method. (b) Median angular error (^∘^) across three kernel aspect ratio (max/min Feret) intervals: 1.0–1.2 (*n* = 239), 1.2–1.5 (*n* = 342), and 1.5–2.0 (*n* = 182). (c) Percentage of kernels exhibiting catastrophic orientation failure (angular error > 30^∘^ ) across the three aspect ratio intervals. Numbers above the bars indicate exact percentages. (d) Qualitative comparison of axis predictions on eight representative broad or near-rounded maize kernels. Black bold arrows represent the manually annotated directed ground-truth (GT) crown-to-pedicel axes; blue arrows denote predictions from our ResNet-18 model; orange solid lines, green dashed lines, and pink dotted lines represent the undirected axes estimated by PCA major axis, Max-Feret, and minAreaRect, respectively.

**Fig. S6.**
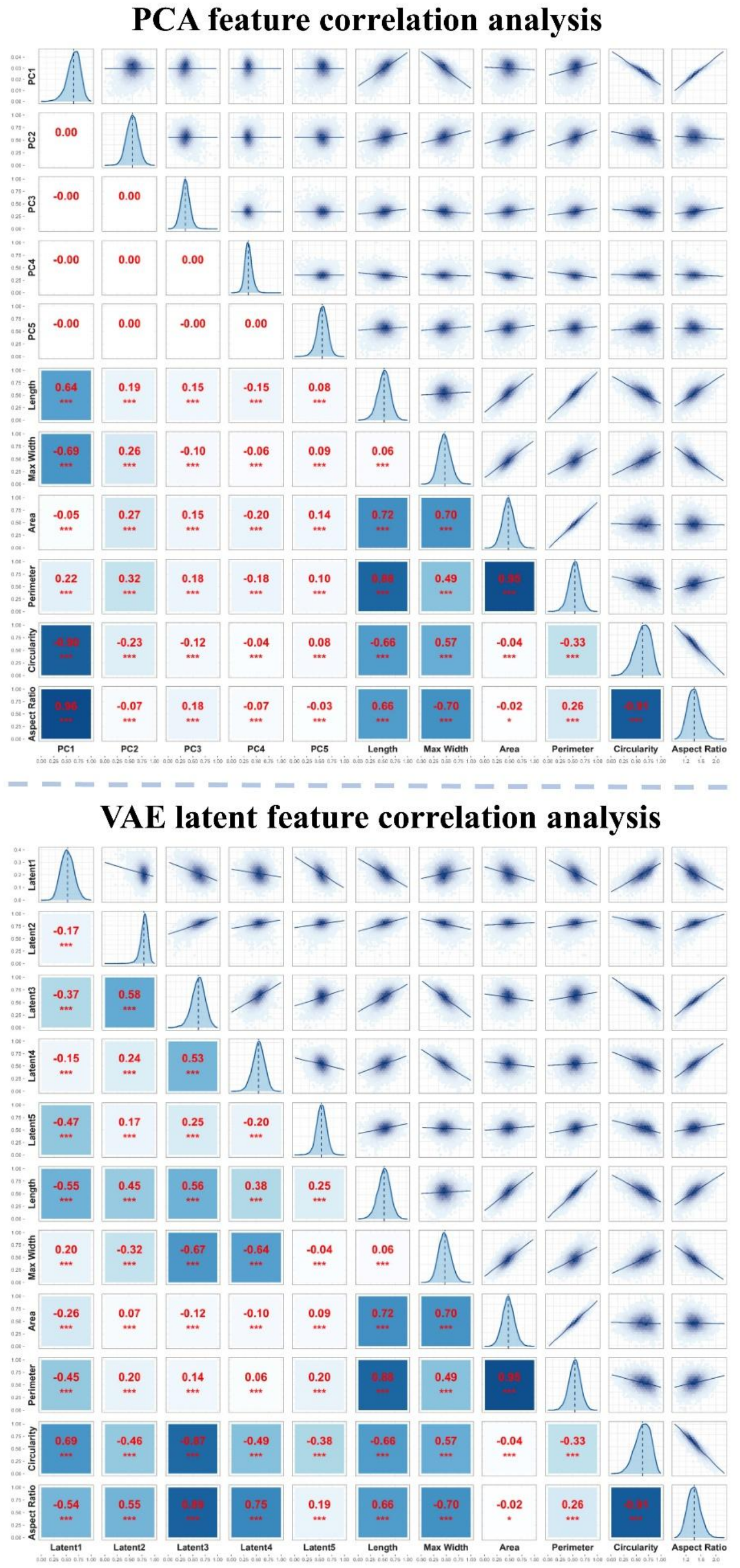
**Correlation analysis between extracted low-dimensional features and traditional morphological traits**. Pairwise correlation matrices comparing conventional phenotypic measurements (Length, Maximum Width, Area, Perimeter, Circularity, and Aspect Ratio) with PCA features (PC1–PC5, upper panel) and variational autoencoder (VAE) latent variables ( *z*_1_-*z*_5_ , lower panel). Diagonal panels show kernel density estimation (KDE) distributions for each individual variable. The upper right triangle displays hexagonal binning (hexbin) density plots with fitted linear regression lines, visually illustrating pairwise data density distributions and trends. The lower left triangle presents Pearson correlation coefficients (*r*), with background color intensity (blue) corresponding to the absolute correlation magnitude. Red numerical values and asterisks indicate the correlation coefficients and their statistical significance levels (* *p*<0.05, ** *p*<0.01, *** *p*<0.001), respectively.

**Fig. S7.**
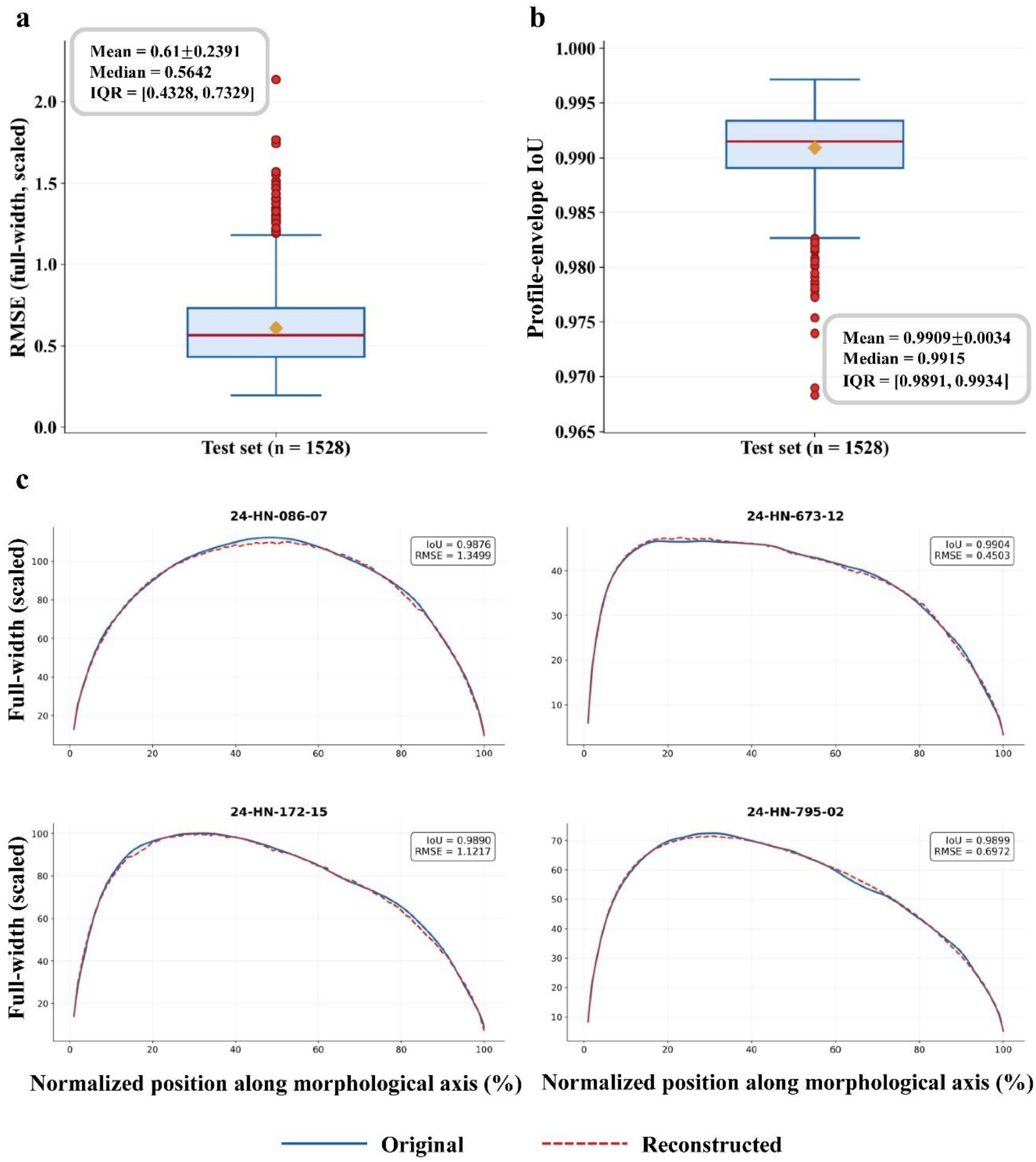
Quantitative evaluation and visual comparison of *β*-VAE reconstruction of sample-level full-width shape profiles on the independent test set (n = 1,528). (a) Distribution of root mean squared error (RMSE) for reconstructed full-width profiles after inverse transformation to the scaled profile space (mean ± SD = 0.61 ± 0.2391; median = 0.5642; IQR = [0.4328, 0.7329]). **(b)** Distribution of profile-envelope Intersection over Union (IoU), calculated from the pointwise overlap between the ground-truth and reconstructed full-width profiles (mean ± SD = 0.9909 ± 0.0034; median = 0.9915; IQR = [0.9891, 0.9934]). **(c)** Representative comparisons between ground-truth (blue solid line) and β-VAE reconstructed (red dashed line) full-width shape profiles along the normalized crown-to-pedicel axis for four representative samples (24-HN-086-07, 24-HN-673-12, 24-HN-172-15, and 24-HN-795-02).

**Fig. S8.**
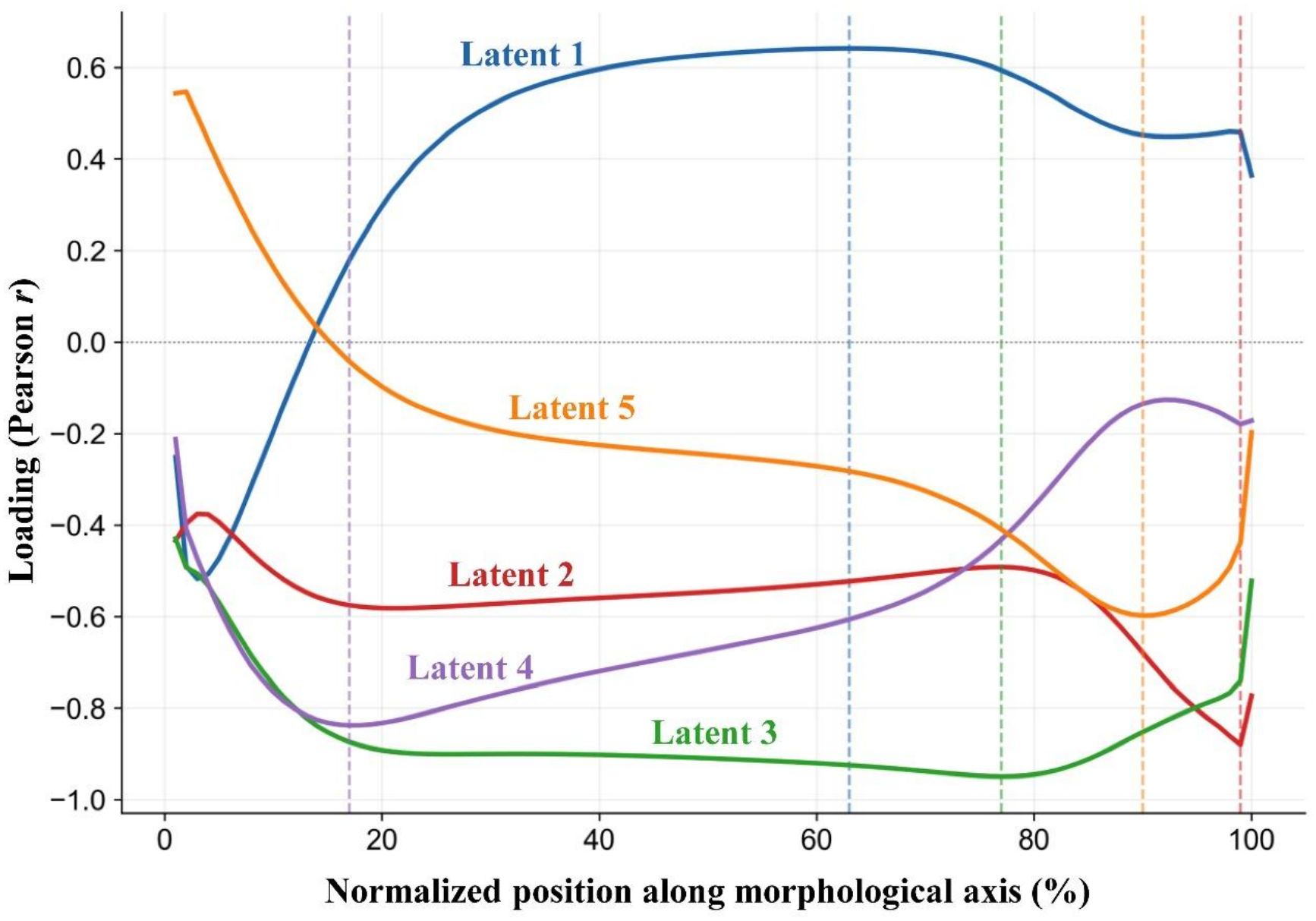
Correlation between *β*-VAE latent variables and kernel width profiles. The panel shows the loading profiles (Pearson *r*) between the five latent variables (*z*_1_--*z*_5_) and kernel widths measured at 100 relative positions along the normalized morphological axis. Different colors represent different latent variables, and the dashed vertical lines indicate the positions where the absolute correlation reaches its maximum, highlighting the kernel regions most strongly associated with each latent dimension.

## Notes

https://github.com/ChangQGuo/MKProfiler

https://huggingface.co/datasets/648121844Gg/MKProfiler_v1.0

### Competing Interest Statement

The authors have declared no competing interest.

